# SUNN-mediated signaling modulates shoot carbon-nitrogen balance and symbiotic nitrogen fixation in *Medicago truncatula*

**DOI:** 10.64898/2026.12.14.773940

**Authors:** Yuchen Wang, Atinder Singh, Kithmee De Silva, Ely Lubash, Laurie B. Leonelli, Matthew D. Brooks

## Abstract

Legumes form symbiotic relationships with nitrogen-fixing rhizobia, allowing them to acquire atmospheric nitrogen through root nodules. Autoregulation of nodulation is a systemic signaling pathway that enables legumes to regulate nodule development in response to nitrogen availability, balancing symbiosis with plant growth. In the model legume, *Medicago truncatula*, the receptor-like kinase SUNN plays a central role in this pathway by perceiving root-derived peptide signals and regulating shoot-derived signals back to root to regulate nodule development. Despite having more nodules, *sunn-1* mutants showed reduced biomass and nitrogen response plasticity, raising the question of how the SUNN receptor kinase is involved in integrating carbon and nitrogen signaling. By comparing nitrogen responses of Medicago plants at two different CO_2_ levels, we observe reduced biomass of *sunn-1* mutants under sufficient nitrogen and elevated CO_2_ compared to wild type. Weighted co-expression network analysis revealed that loss of SUNN disrupts leaf nitrogen-responsive transcriptional pathways, including photosynthesis, nitrogen metabolism, and post-translational regulation. By constructing gene regulatory networks, we identified several transcription factors, including MtNAC1 and MtNAC47, as downstream regulators of SUNN-dependent, nitrogen-responsive gene expression. Predicted regulatory relationships with target genes were validated using DNA affinity purification sequencing and transient overexpression of the transcription factors in Medicago leaves. Together, these results suggest that SUNN-mediated autoregulation not only controls nodule development in the root, but is also important for shoot carbon-nitrogen signaling in *Medicago truncatula*.

## Introduction

Legumes form symbiotic relationships with nitrogen-fixing rhizobia, allowing them to assimilate atmospheric nitrogen through root nodules. This process of biological nitrogen fixation (BNF) allows legumes to survive under nitrogen-limited conditions (Penmetsa et al., 2003; Roy et al., 2020). However, compared to direct nitrogen assimilation from soil, BNF requires a greater carbon investment from the host plant to support the nitrogenase activity of the symbiotic bacteria (Vance and Heichel, 1991; Schnabel et al., 2005; Schwember et al., 2019; Booth et al., 2021). To balance the benefits and costs of symbiosis, legumes regulate nodule development and activity in response to soil nitrate availability to ensure that BNF is activated only when it is needed by the plant (Nishida and Suzaki, 2018; Roy et al., 2020).

Autoregulation of the nodulation(AON), described in legumes including *Lotus japonicus*, soybean (*Glycine max*), pea (*Pisum sativum*), and *Medicago truncatula* (Buzas and Gresshoff, 2007; Li et al., 2009; Schnabel et al., 2023; Gresshoff et al., 2025), is a systemic signaling pathway that negatively controls nodule development through long-distance communication between the root and shoot based on root nitrogen supply (Oka-Kira and Kawaguchi, 2006; Lagunas et al., 2019; Roy et al., 2020). This pathway involves root-derived mobile *CLAVATA3*/*EMBRYO SURROUNDING REGION-related* (CLE) peptides that travel from the root to the shoot, where they are perceived by the shoot receptor kinase SUPER NUMERIC NODULES (SUNN) (Okamoto et al., 2009; Mortier et al., 2010a; Okamoto et al., 2013). This perception then regulates shoot-derived small RNA, miR2111, which travels back to the root to coordinate inhibition of nodule development (Magori et al., 2009; Gautrat et al., 2019; Moreau et al., 2021; Zhang et al., 2021). *sunn* mutants produce excessive numbers of nodules, and display reduced primary root growth compared with wild-type plants (Penmetsa et al., 2003). Because of this well-defined phenotype and abundant genetic resources, *M. truncatula* is well suited to dissecting shoot responses downstream of SUNN.

Alongside the discovery of SUNN’s role in AON, several studies have shown that *sunn* mutants also display altered plant growth traits compared with wild-type plants. In response to nitrogen availability, *sunn* mutants exhibit reduced nitrogen-response plasticity, resulting in reduced biomass accumulation, shorter roots under low-nitrogen conditions, and higher tissue nitrogen concentrations relative to wild-type plants (Jin et al., 2012; Goh et al., 2018; van Noorden et al., 2025). Elevated CO_2_ promotes growth in the *sunn* mutants, yet its biomass is smaller than that of the wild type grown under the same conditions (Jin et al., 2012; Cabeza et al., 2014; Qiao et al., 2021; Zhang et al., 2023). In response to nitrogen or CO_2_, the *sunn* mutants show reduced growth compared to the wild type, suggesting that SUNN not only restricts nodule number through the AON pathway but may also coordinate symbiotic nitrogen fixation with plant growth and nutrient/resource allocation. To date, only limited work has examined *sunn* mutant growth relative to wild type under combined CO and nitrogen conditions (Jin et al., 2012), leaving gaps in our understanding of how SUNN-mediated signaling influences carbon and nitrogen metabolism across varying nutrient landscapes. Furthermore, previous studies have focused primarily on characterizing physiological traits such as nodulation and biomass, with transcriptomic analyses largely limited to roots and nodules (Schnabel et al., 2010; Schnabel et al., 2023; Pereira et al., 2024). As a result, the mechanisms underlying SUNN-dependent growth responses in shoot tissues remain poorly understood and activation of shoot-to-root signals after CLE-SUNN perception is not well characterized.

To address these gaps, this study explores the role of the SUNN receptor-like kinase in regulating shoot carbon and nitrogen metabolism at both physiological and transcriptomic levels. We performed a factorial experiment with varying levels of nitrogen and CO_2_ in the model legume *Medicago truncatula*. We investigated how dysfunctional SUNN affects shoot responses to nitrogen and carbon availability by measuring root and shoot physiological traits and examining leaf transcriptomic responses. Weighted gene co-expression network analysis (WGCNA) (Langfelder and Horvath, 2008) was used to identify co-expressed gene clusters that were then associated with physiological traits of interest. From the selected gene clusters, we constructed a TF-target gene directed gene regulatory network (GRN) and used it to predict potential TF candidates that are downstream of SUNN receptor-like kinase signaling. These TF candidates were validated using transient overexpression *in planta* followed by RNA-seq to confirm altered expression of target genes in combination with *in vitro* DAP-seq binding assays. Collectively, we show that SUNN receptor kinase is essential for integrating BNF and soil nitrogen signals and modulating shoot metabolism. We further identified and validated the targets of transcription factor candidates that are downstream regulators of SUNN-dependent nitrogen dependent pathways in leaves.

## Materials and Methods

### Plant materials and growth conditions

*Medicago truncatula* A17 and *sunn-1* seeds from the same genetic background were released from the seedcoat using a coffee grinder and scarified with sandpaper. The scarified seeds were sterilized in a 100% bleach solution for 5 minutes at room temperature, followed by three rinses with distilled water. The sterilized seeds were placed on 1% (w/v) agar plates and incubated vertically in the dark at 4°C for 3 days, then at 25°C overnight. The plates were subsequently transferred to a growth chamber with a light intensity of 100 µmol m ² s ¹ for 3 days. After the cotyledons had developed, the seedlings were transplanted into 4-inch pots filled with a 50:50 (v/v) mixture of coarse (Turface MVP, PROFILE, Buffalo Grove, IL, USA) and fine turface (Greens Grade, PROFILE, Buffalo Grove, IL, USA). The soil substrate was mixed, washed, autoclaved, and cooled prior to use. Transplanted seedlings were grown under ambient CO_2_ conditions with dome covers for one week, with water applied as needed. Plants were maintained in growth chambers under a 16/8-hour day/night cycle at 22°C with a light intensity of 200 µmol m ² s ¹. At the beginning of the second week after transplanting, 50 mL of 0.5× Hoagland solution (de Silva et al., 2025) without nitrate was added to each pot. Two days later, 1 mL of an *Ensifer* strain A243 culture was inoculated into each pot. The bacterial culture had been grown in modified arabinose-gluconate media (MAG) for 3 days and diluted to an optical density (OD) of 0.3. The MAG medium was prepared per liter with 1.3g HEPES, 1.1 g MES, 1 g yeast extract, 1 g L-arabinose, 1 g D-gluconic acid, 0.22 g KH PO, and 0.25 g Na SO. The medium was supplemented with 2 mL NH_4_Cl stock (16 g/100 mL) and 1 mL each of FeCl_2_ (0.67 g/100 mL), CaCl_2_ (1.5 g/100 mL), and MgSO_4_ (18 g/100 mL) stock solutions. The pH was adjusted to 6.6. Following inoculation, the plants were maintained at ambient CO_2_ levels for another 5 days. In the third week after transplanting, half of the plants were transferred to a chamber with elevated CO_2_ (600 ppm) while the other half were kept at ambient CO_2_ (450 ppm). Plants were bottom-watered every 2–3 days with equal volumes of distilled water and fertilized once a week by adding 50 mL of 0.5× Hoagland solution supplemented with either 2.5, 5, 10, or 20 mM KNO_3_ to the saucer of each pot for four weeks.

### Plant biomass, carbon, and nitrogen trait measurements

Plants were harvested at the beginning of week 5 of treatment, corresponding to 57 days after germination. During harvest, shoots and roots were separated. Roots, including attached nodules, were washed with distilled water to remove soil particles and then blotted dry with paper towels. All tissues were dried at 60°C for 72 h, and dry weight was measured using a microbalance. Nodules were then detached from the dried roots and weighed separately using a microbalance.

To measure carbon and nitrogen content, dried tissue was ground into a fine powder using a mortar and pestle and further homogenized using a bead beater. Approximately 2–3 mg of powdered tissue was weighed into tin capsules and analyzed for total carbon and nitrogen concentrations using an elemental analyzer (Elementar Vario Cube Elemental Analyzer; Elementar Analysensysteme GmbH, Inc., Langenselbold, Hesse, Germany). The analysis was used to obtain percent C, percent N, and δ¹ N values (Seyfried et al., 2025). The percentage of shoot nitrogen derived from the atmosphere (%Ndfa) was calculated from δ¹ N values using the ¹ N natural abundance method. The formula used was:

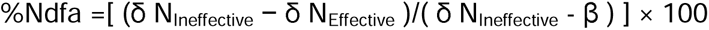

Non-nodulating *dmi1* mutant plants grown under the corresponding nitrogen and CO_2_ conditions were used as reference plants. The β value was determined using inoculated A17 plants grown under 0 mM nitrogen in both ambient and elevated CO_2_ conditions.

### Chlorophyll content measurement

At the end of the fourth week of treatment, relative chlorophyll content was estimated using a SPAD chlorophyll meter. Measurements were taken from leaves at the third leaf node. For each plant, three readings were taken from the same leaf and averaged to improve measurement consistency and minimize variation caused by probe placement.

### Leaf RNA extraction, RNA-sequencing and differentially expressed gene identification

At the end of the fourth week of treatment, two leaf punches of 10 mm diameter were collected from the trifoliate leaf (terminal leaflet and one lateral leaflet) at the third leaf node of each plant. Leaf punches were placed in tubes containing ceramic beads and flash-frozen in liquid nitrogen. Frozen tissue was homogenized using a bead beater (FastPrep-24; MP Biomedicals). RNA was extracted using the RNeasy Plant Mini Kit (Qiagen). Total RNA was poly(A)-selected, and libraries were prepared using the KAPA HyperPrep Stranded mRNA Library Kit (Roche). Libraries were pooled, and sequenced on one lane of an Illumina NovaSeq X 25B flow cell using a 300-cycle paired-end run configuration. At least 30 million read pairs were obtained from each library. Adapter trimming and quality filtering were performed using BBDuk from the BBTools suite (Joint Genome Institute). Filtered reads were aligned to the Medicago truncatula A17 reference genome, MtrunA17v5.0 (Pecrix et al., 2018), using HISAT2 (Kim et al., 2015). Gene-level read counts were generated using featureCounts (Liao et al., 2014). Transcriptomic responses to nitrogen concentration, CO_2_ treatment, genotype line, and their pairwise interactions were evaluated using DESeq2 (Love et al., 2014). Nitrogen concentration was modeled as a numeric variable, and replicate was included in the model to account for batch effects. Genes with a Benjamini-Hochberg FDR adjusted p-value < 0.05 were considered significantly differentially expressed. These differentially expressed genes (DEGs) were subsequently used to prioritize transcription factor candidates within the inferred gene regulatory networks.

### Weighted gene co-expression network analysis

Weighted gene co-expression network analysis (Langfelder and Horvath, 2008) was performed using all expressed genes from shoot RNA-seq samples. Variance-stabilized expression values were used as input for network construction. A signed weighted co-expression network was constructed with the WGCNA R package. The soft-thresholding power was selected based on scale-free topology fit and mean connectivity, with a power of 10 used for final network construction. Genes were assigned to co-expression modules by hierarchical clustering followed by dynamic tree cutting. Module eigengenes were calculated as representative expression profiles for each module and were correlated with physiological traits of interest. Modules with significant module–trait correlations were selected for Gene Ontology biological process enrichment with the topGO R package (Alexa et al., 2006), using the classic algorithm and Fisher’s exact test. GO terms were considered significantly enriched at a Benjamini-Hochberg FDR adjusted p-value < 0.05.

### Gene regulatory network inference and analysis

TF-target gene regulatory networks were inferred using four complementary network inference methods from two methodological classes: mutual information-based approaches, including ARACNE (Margolin et al., 2006) and CLR (Faith et al., 2007), and tree-based machine learning approaches, including GENIE3 (Huynh-Thu et al., 2010) and OutPredict (Cirrone et al., 2020). Genes from selected WGCNA modules and the DEGs were used as candidate targets, while all expressed *Medicago truncatula* transcription factors identified based on Arabidopsis transcription factor orthology were used as candidate regulators. For each of the four methods, all inferred TF–target edges were retained, and self-regulatory edges were removed. Within each network inference method, TF–target edges were ranked by edge weight. The four method specific rankings were then combined by calculating the geometric mean rank for each edge across methods. Integrated TF–target edges were ranked according to their geometric mean rank. The final consensus network was generated by retaining only edges of transcription factors with significant differentially expressed response, followed by selection of the top 3% of ranked edges as high-confidence regulatory interactions.

Cluster-specific subnetworks were extracted from the final consensus network by retaining edges whose target genes belonged to the selected WGCNA cluster. For each TF, enrichment of its targets within the cluster-specific subnetwork relative to the full consensus network was assessed using a hypergeometric test with the phyper function in R. Within each cluster-specific subnetwork, TFs were ranked primarily by subnetwork outdegree, followed by adjusted enrichment p-value and enrichment ratio. The top 10 TFs from each subnetwork were further examined based on their expression patterns and target-gene GO enrichment from both pooled subnetwork targets and consensus-network targets. Gene Ontology biological process enrichment was performed using the topGO R package (Alexa et al., 2006) with weight01 algorithm and fisher’s exact test. Terms with p-value < 0.05 were considered enriched, and p-value < 0.01 were considered significantly enriched.

### DAP-seq and analysis

Genomic DNA (gDNA) was extracted from aerial tissue (leaves and stem) of 10d-old *Medicago truncatula* A17 seedlings. Approximately 5µg gDNA was sheared to ∼200bp fragments using a Covaris M220 ultrasonicator. The sonicated DNA was end-repaired (Thermo Fisher Scientific, Waltham, MA, USA), A-tailed (Klenow fragment, New England Biolabs, Ipswich, MA, USA), and ligated to annealed Y-adapters (T4 DNA ligase, Promega, Madison, WI, USA). The DNA fragments were purified in between steps (Qiagen MinElute Reaction Cleanup kit, QIAGEN, Hilden, Germany), quantified (Qubit HS assay, Thermo Fisher Scientific, Waltham, MA, USA), and assessed by PCR using adapter-ligating primers. Two independent DAP-seq experiments were performed for each TF using the same pooled gDNA libraries. TFs were cloned into pIX-HALO vector (ABRC stock number: CD3-1742, Arabidopsis Biological Resource Center, The Ohio State University, Columbus, OH, USA) using LR gateway reaction (Thermo Fisher Scientific, Waltham, MA, USA) and expressed using the T7 TnT® Coupled Reticulocyte Lysate (Promega, Madison, WI, USA). HALO-TF proteins were immobilized using Magne® HaloTag® beads (Promega, Madison, WI, USA), washed, and incubated with 300ng adapter-ligated DNA. The TF-bound DNA was released from the beads at 98°C/10min, followed by immediately cooling on ice before using them in a PCR enrichment step. The amplified PCR products (∼200-500bp size) were gel-purified (Zymo gel extraction kit, Zymo Research, Irvine, CA, USA), pooled, quantitated by qPCR, and sequenced on a NovaSeq X Plus 10B lane generating 150bp paired-end reads.

Reads were adapter- and quality-trimmed with BBDUK (BBMap v38.36), retaining reads ≥50 bp with minimum quality 20, and aligned to the Medicago genome (BWA aligner v0.7.17). Alignment files were processed with SAMtools v1.12 and PCR duplicate reads were removed using Picard v2.27.5. Peaks were called with MACS2 in narrow mode at FDR <0.05 using the two HALO-only control samples as a background. FRiP was calculated as the fraction of mapped reads present in peak regions using BEDTools (v2.28) and SAMtools. High-confidence peaks used for downstream analyses were defined as peaks shared between replicates. Peaks were annotated with ChIPseeker v1.38 using a TxDb object generated from the Medicago GFF3 annotation file. Top1000 peaks based on q-value were used for motif discovery with MEME-ChIP utilizing a second-order Markov background model. DAP-seq motifs were compared with the Arabidopsis DAP-seq motif database (ArabidopsisDAPv1) using Tomtom.

### Medicago transient transformation

*Medicago truncatula* A17 plants were grown in BM6 potting mix under short-day conditions with an 8 h light/16 h dark photoperiod at a light intensity of 50 µmol m ^2^ s ^1^ for approximately one month. Agrobacterium tumefaciens strain AGL1 carrying pEarlyGate100-TF constructs or empty-vector controls was grown in LB medium with the appropriate antibiotic for approximately two days at 28°C with shaking at 200 rpm. On the day of infiltration, cultures were pelleted and resuspended in a 1× infiltration buffer containing 10 mM NaCl, 1.75 mM CaCl_2_, and 0.025% Tween-20. Bacterial suspensions were adjusted to an OD_600_ of 1.0, supplemented with 100 µM acetosyringone, and incubated for 3 h in the dark with shaking at 200 rpm. Right before infiltration, plants were vacuum-treated for 2 min and then infiltrated using a 1 mL needleless syringe. Bacterial suspension was gently pressed into young trifoliate leaves from the second or the third nodes until visible infiltration was observed. Infiltrated plants were returned to the growth chamber. Leaf tissue was harvested 3 days post-infiltration and immediately frozen in liquid nitrogen for RNA extraction and sequencing.

## Results

### Hyper-nodulation mutant *sunn-1* shows reduced biomass compared to wild type at high nitrogen

To assess the impact of SUNN receptor-like kinase on plant responses to nitrogen and carbon availability, we conducted a factorial experiment using the wild-type *Medicago truncatula* (A17) and the *sunn-1* mutant. Plants were grown under two CO_2_ concentrations (450 ppm and 600 ppm) and four nitrogen levels (2.5, 5, 10, and 20 mM) (Figure 1A, Supplemental Dataset 1).

**Figure 1.**
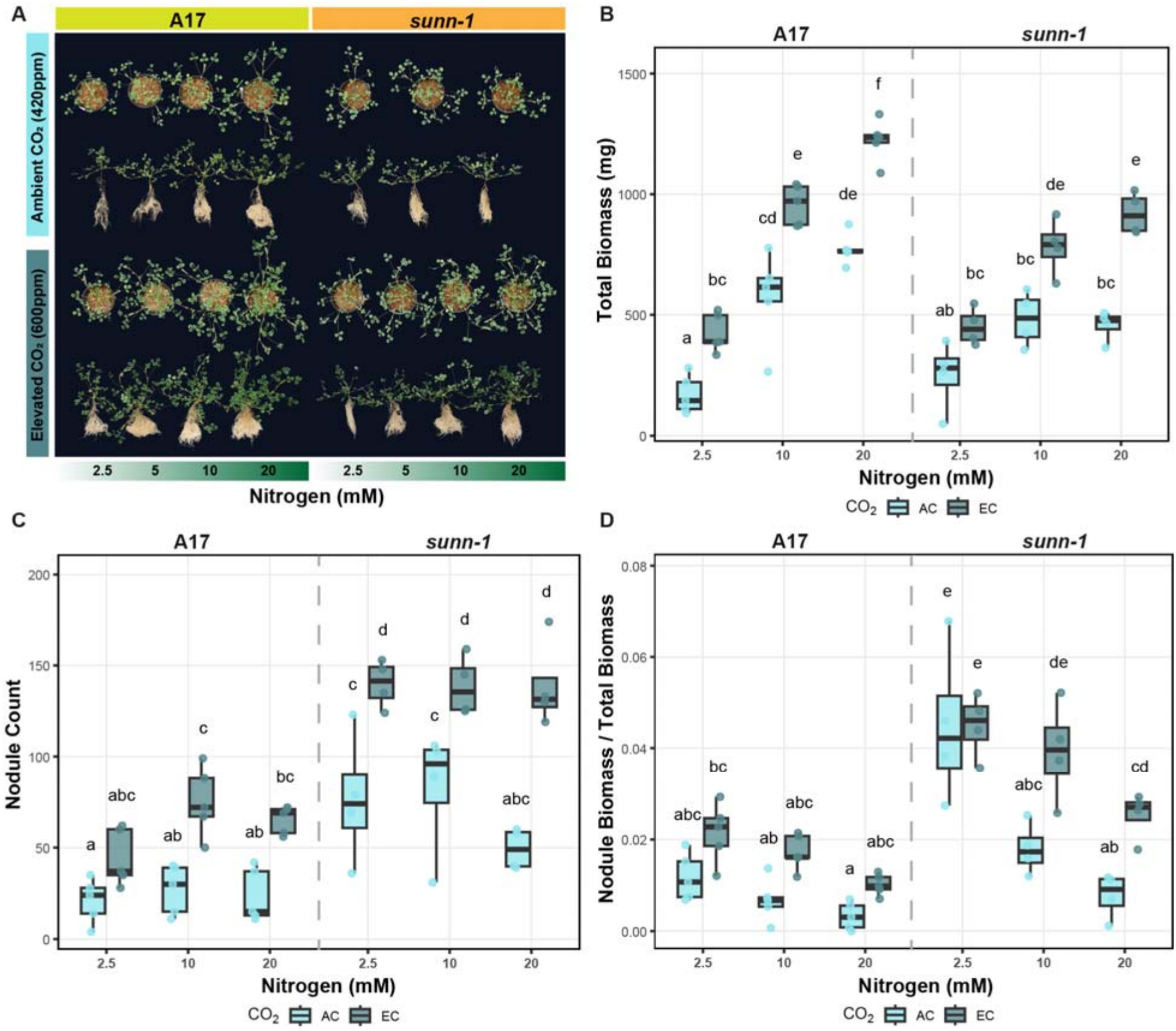
The *sunn-1* mutant is disrupted in carbon allocation between organs. (A) Experimental design showing the factorial combination of nitrogen and CO2 treatments, with representative plants from each treatment group. Box plots showing (B) total plant dry biomass, (C) nodule count, and (D) proportion of total plant biomass allocated to nodules, calculated as nodule dry biomass divided by total plant dry biomass. Data were analyzed using a three-way ANOVA (line × nitrogen × CO2) followed by Tukey’s HSD post-hoc test. Groups that share a letter are not significantly different (p-value < 0.05) (n = 4-5 plants per group). **Alt Text:** Images showing the experiment set up and representation of plants grown under each condition (subfigure a), and box plots showing physiological trait measurements of total plant dry biomass, nodule count and proportion of total plant biomass allocated to nodules. (subfigures b, c, d, respectively)

Total biomass of A17 plants increased as soil nitrogen availability increased, with plants grown at elevated CO_2_ having higher biomass than plants grown at ambient CO_2_ across all nitrogen dosages (Figure 1B). In the *sunn-1* mutant, a significant increase in total plant biomass in response to increasing soil nitrogen was not observed under ambient CO_2_ but was observed under elevated CO_2_ (Figure 1B). Although elevated CO_2_ enhanced the biomass of *sunn-1* relative to ambient CO_2_, *sunn-1* plants were significantly smaller than A17, except under low nitrogen conditions where biomass was not significantly different between lines. Shoot and root biomass had a similar pattern to total biomass (Figure S1A-B). *sunn-1* had a higher shoot-to-root biomass ratio than A17 (Figure S1C, p-value 1.98x 10^-8^). As expected from its hypernodulation phenotype, nodule counts were significantly higher in *sunn-1* mutant across most conditions, except under high nitrogen at ambient CO_2_ (Figure 1C). For both lines, increased CO_2_ level strongly increased nodule count. A weaker but similar trend was observed in nodule biomass (Figure S1D). To account for differences in overall plant size, we calculated the ratio of nodule biomass to total plant biomass as a measure of relative allocation of biomass to nodules. Generally, *sunn-1* mutants allocate much more carbon to nodules compared to A17, except under high nitrogen levels at ambient CO_2_ (Figure 1D). Interestingly, we observed that carbon allocation to nodules decreased in *sunn-1* mutant plants as nitrogen concentration increased (Figure 1D).

We also observed a different nodule morphology between lines and treatments. At ambient CO_2_, nodules on A17 plants grown at low nitrogen were larger, elongated, and branched, while at high nitrogen nodules were smaller, more spherical, and occurred more frequently as solitary structures than clusters (Figure S1E). For A17 plants grown at elevated CO_2_, nodules were larger, elongated, and branched at both low and high nitrogen. This morphological change is not present in *sunn-1* in response to nitrogen under both CO_2_ levels, where the nodules were mostly elongated and clustered as branches (Figure S1F). Overall, we found that the hypernodulated mutant *sunn-1* had reduced biomass and disrupted carbon allocation between tissues.

### SUNN is important for efficient carbon-nitrogen resource utilization

Overall, in our experimental matrix nitrogen accumulation in *sunn-1* did not differ from A17. The total shoot nitrogen levels increased in both lines as soil nitrogen increased, and was generally higher at elevated CO_2_ compared to ambient CO_2_ (Figure 2A). In A17, the shoot C/N ratio remained stable across treatments (Figure 2B). However, *sunn-1* consistently had a lower shoot C/N ratio than A17, suggesting a general nitrogen enrichment in the shoot tissue of the *sunn-1* mutant (Figure 2B). Interestingly, in *sunn-1*, shoot C/N ratio was higher in plants grown at elevated CO_2_ compared to ambient CO_2_, but only at 10 and 20 mM nitrogen (Figure 2B). In both lines, as soil nitrogen levels increased we observed a decrease in the nitrogen derived from the atmosphere (%Ndfa), a measure of nitrogen fixed by bacteria in nodules (Figure 2C). No significant difference in total shoot nitrogen from the soil (Figure S2A) or total shoot fixed nitrogen (Figure S2B) was observed.

**Figure 2.**
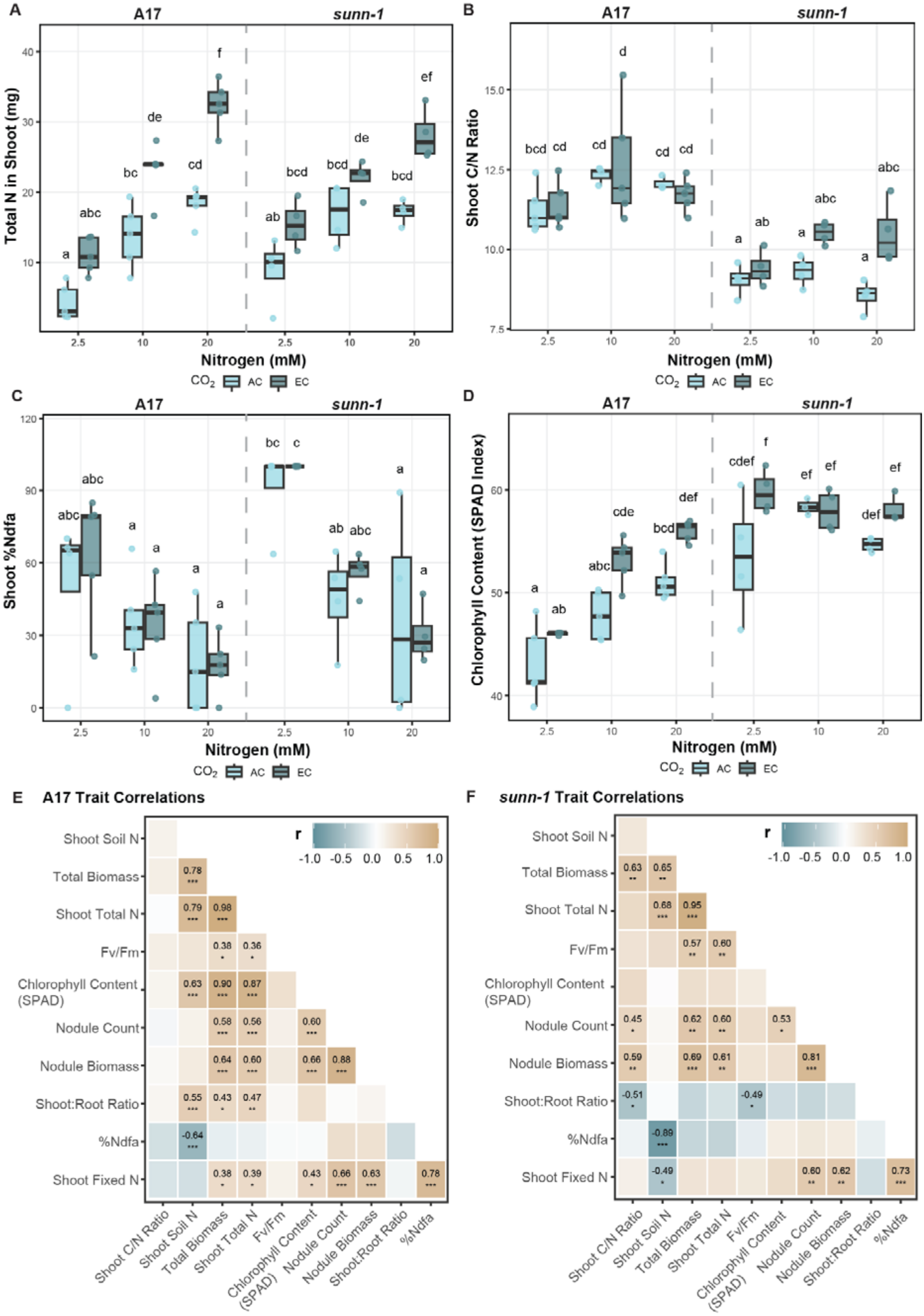
Nitrogen enrichment in sunn-1 mutant does not translate into plant growth. Box plots showing (A) total shoot nitrogen, (B) shoot C/N ratio, (C) %nitrogen derived from atmosphere (%Ndfa), and (D) chlorophyll content estimated using SPAD photometer. Data were analyzed using a three-way ANOVA (line × nitrogen × CO2) followed by Tukey’s HSD post-hoc test. Groups that share a letter are not significantly different (p-value < 0.05). (E and F) Physiological trait correlation within A17 and sunn-1, respectively. Asterisk indicates significant correlation between traits. (*, p-value <0.05; **, p-value < 0.01; ***, p-value < 0.001) (n = 4-5 plants per group) **Alt Text:** Graphs comparing physiological traits including total shoot nitrogen, shoot carbon-to-nitrogen ratio, percent nitrogen derived from atmosphere and chlorophyll content estimation between A17 and *sunn-1* under each nitrogen and CO_2_ conditions (subfigure a-d, respectively), with correlation analysis between all measured physiological traits within each line, A17 and *sunn-1* (subfigure e and f).

Because plants allocate a large proportion of leaf nitrogen to support photosynthesis for carbon fixation, and chlorophyll content can reflect nitrogen investment in the photosynthetic apparatus (Evans, 1989), we next asked whether the two lines differed in nitrogen investment in photosynthetic pigments. Chlorophyll content, estimated using the SPAD meter, increased with nitrogen dose in A17 (Figure 2D) as expected. In contrast, *sunn-1* had higher chlorophyll content across all treatments and showed no response to soil nitrogen level (Figure 2D). Neither the maximum photochemical efficiency of photosystem II (Fv/Fm), nor photochemical efficiency in response to different light level differed between lines (Figure S2C-D) indicating these pigment differences in the *sunn-1* mutant did not impact the light reactions of photosynthesis.

To determine how growth, nitrogen assimilation and photosynthesis traits are coordinated, we next examined correlation among physiological traits in A17 compared to *sunn-1*. In A17, chlorophyll content was positively correlated with total biomass and shoot nitrogen, derived from both soil and biological nitrogen fixation (BNF) (Figure 2E). However, none of these traits significantly correlated with chlorophyll content in *sunn-1* (Figure 2F). Likewise, the shoot-to-root ratio positively correlated with total biomass and total nitrogen content in A17, but not in the *sunn-1* mutant. Interestingly, shoot C/N ratio does not correlate with any other traits in A17 (Figure 2E), whereas it was positively correlated with nodule count, nodule biomass and total biomass in *sunn-1* (Figure 2F). For BNF related traits (nodule biomass, %Ndfa, and shoot fixed N), shoot fixed nitrogen is positively correlated with total biomass and shoot total nitrogen in A17 but not in *sunn-1* (Figure 2E-F). Collectively, the results indicate that the plant biomass is decoupled from chlorophyll content and that carbon and nitrogen utilization in the *sunn-1* mutant is inefficient. We hypothesize that loss of SUNN-signaling impairs the coordination between nitrogen sensing and regulation of growth in the shoot.

### Loss of SUNN alters transcriptional responses to nitrogen and CO_2_

Based on the physiological data, we asked whether loss of SUNN disrupts transcriptional programs that coordinate carbon and nitrogen signaling in the shoot. RNA-seq on leaf tissue revealed that genotype had the strongest effect on the transcriptome, resulting in 3,748 differentially expressed genes (DEGs) between *sunn-1* and A17 (Figure S3, Supplemental Dataset 2). By comparison, we found 2128 DEGs responded to nitrogen treatment (Figure S3) and only 397 DEGs that responded to CO_2_ (Figure S3). While only 27 genes had a significant two-way interaction (Figure S3), 1068 DEGs were responsive to both nitrogen and genotype (Fisher’s exact test, p-value < 1 × 10^-300^) Interestingly, among these 1068 DEGs, 887 were up-regulated in *sunn-1* mutant relative to wild-type and up-regulated in response to increasing nitrogen (Fisher’s exact test, p-value < 1 × 10^-100^, Figure 3B). 171 DEGs are down-regulated in *sunn-1* and down-regulated in response to nitrogen (Fisher’s exact test, p-value < 2.71 × 10^-61^), and 10 genes responded in opposite directions to genotype and nitrogen (Figure 3B). This suggests that the SUNN pathway has a large impact on the expression of leaf nitrogen-responsive genes. To further explore the functional pathways altered between A17 and *sunn-1*, we examined GO enrichment among the line-responsive DEGs. GO enrichment analysis showed that genes upregulated in *sunn-1* were mainly enriched for translational processes, ribosome biogenesis, and RNA modification; whereas genes downregulated in *sunn-1* were enriched for nitrogen starvation response, plant defense response, and protein modification such as phosphorylation and ubiquitination (Figure 3C-D).

**Figure 3.**
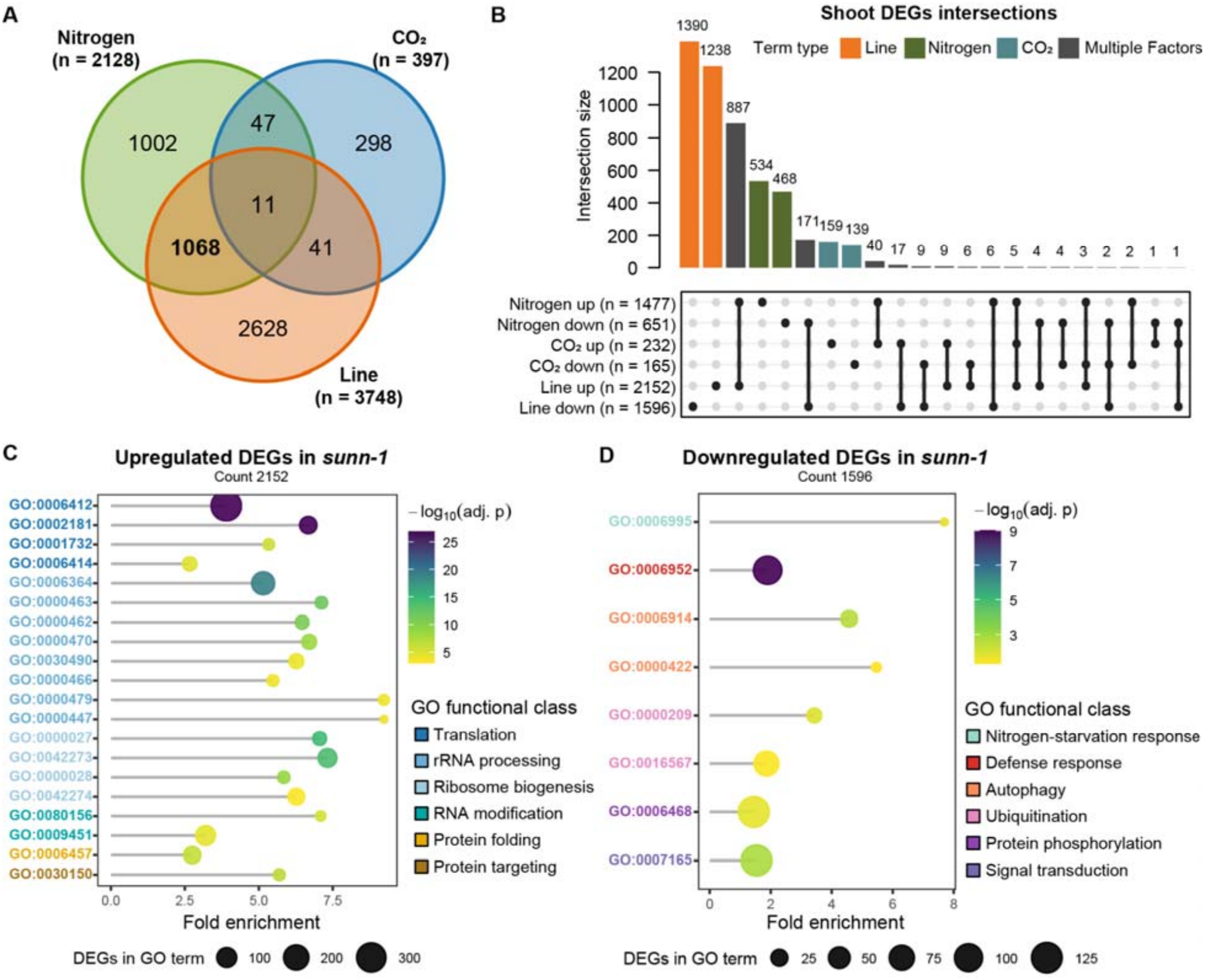
Lack of SUNN has a large impact on shoot gene expression and modulates nitrogen-responsive genes. (A) Venn plot showing intersection of DEGs in response to Line, Nitrogen and CO_2_. (B) Overlap among genes upregulated or downregulated in response to Line, Nitrogen, and CO_2_. (C andD) Top gene ontology biological process terms enriched among genes expressed at higher and lower levels in *sunn-1* relative to A17, respectively. **Alt Text:** Graphical representation of identified differentially expressed genes counts in response to SUNN mutation, nitrogen and CO_2_ treatments (subfigure a and b), and the gene ontology enrichment representing the functional pathway of up and down regulated genes due to dysfunctional SUNN (subfigure c and d).

### Co-expression modules linked to growth traits are preserved in *sunn-1*

We expanded the transcriptome analysis to all expressed genes to identify broader co-expression patterns that are associated with physiological traits. Weighted gene coexpression network analysis (WGCNA) grouped 24,733 leaf expressed genes into 29 co-expression modules using a soft-thresholding power of 10 (Figure S4A-B, Supplemental Dataset 3). Module eigengene-to-trait correlation revealed that the royalblue module had strong positive correlation with total biomass, while the lightyellow module was negatively correlated with total biomass (Figure S5A). Eigengene expression of both modules responded to CO_2_ in A17 and *sunn-1*, however the royalblue module had no nitrogen response in *sunn-1* mutants (Figure S5B). The royalblue module had GO-enrichment for secondary metabolism pathways whereas the lightyellow module was largely enriched for sterol, steroid, and saponin metabolism (Figure S5B, Table S1). The brown module, which was negatively correlated with shoot C/N ratio, was enriched for ribosome biogenesis and translation, consistent with the upregulated DEGs in *sunn-1* identified by DESeq2 (Figure S5A, Table S1). The skyblue and darkgreen modules showed strong positive correlations with total shoot soil nitrogen (Figure S5A) and positively responded to increased soil nitrogen in both lines (Figure S5B). The skyblue module was enriched for nitrate assimilation and nitrate metabolic processes (Table S1).

## Co-expression modules responsive to BNF activity are disrupted in *sunn-1*

We next examined the correlation of module eigengenes to BNF-related traits. When trait data for A17 and *sunn-1* samples were combined in the correlation analysis, modules did not show strong correlation with BNF-related traits (Figure 4A, r < 0.5). We therefore examined module–trait correlations within each line separately. Interestingly, many modules show strong correlation with these BNF-related traits in A17 while few modules had significant correlation to traits *sunn-1* (Figure 4A). The red and green modules were negatively correlated with each other, and both showed significant correlations with %Ndfa and total shoot fixed nitrogen in A17 but not in *sunn-1* (Figure 4A). The eigengene expression of both red and green modules showed significant nitrogen responses in A17 but not in *sunn-1* (Figure 4B). The red module, upregulated in *sunn-1,* was enriched for amino acid metabolism and light harvesting (Figure 4C, Table S1). The green module, largely downregulated in *sunn-1,* was enriched for autophagy and post-translational protein modification processes such as ubiquitination and phosphorylation (Table S1). This is consistent with the enrichment of nitrogen starvation response, autophagy and protein ubiquitination observed among DEGs downregulated in *sunn-1*. Both modules were also enriched for DEGs that respond to nitrogen and genotype in the same direction (Figure S6A).

**Figure 4.**
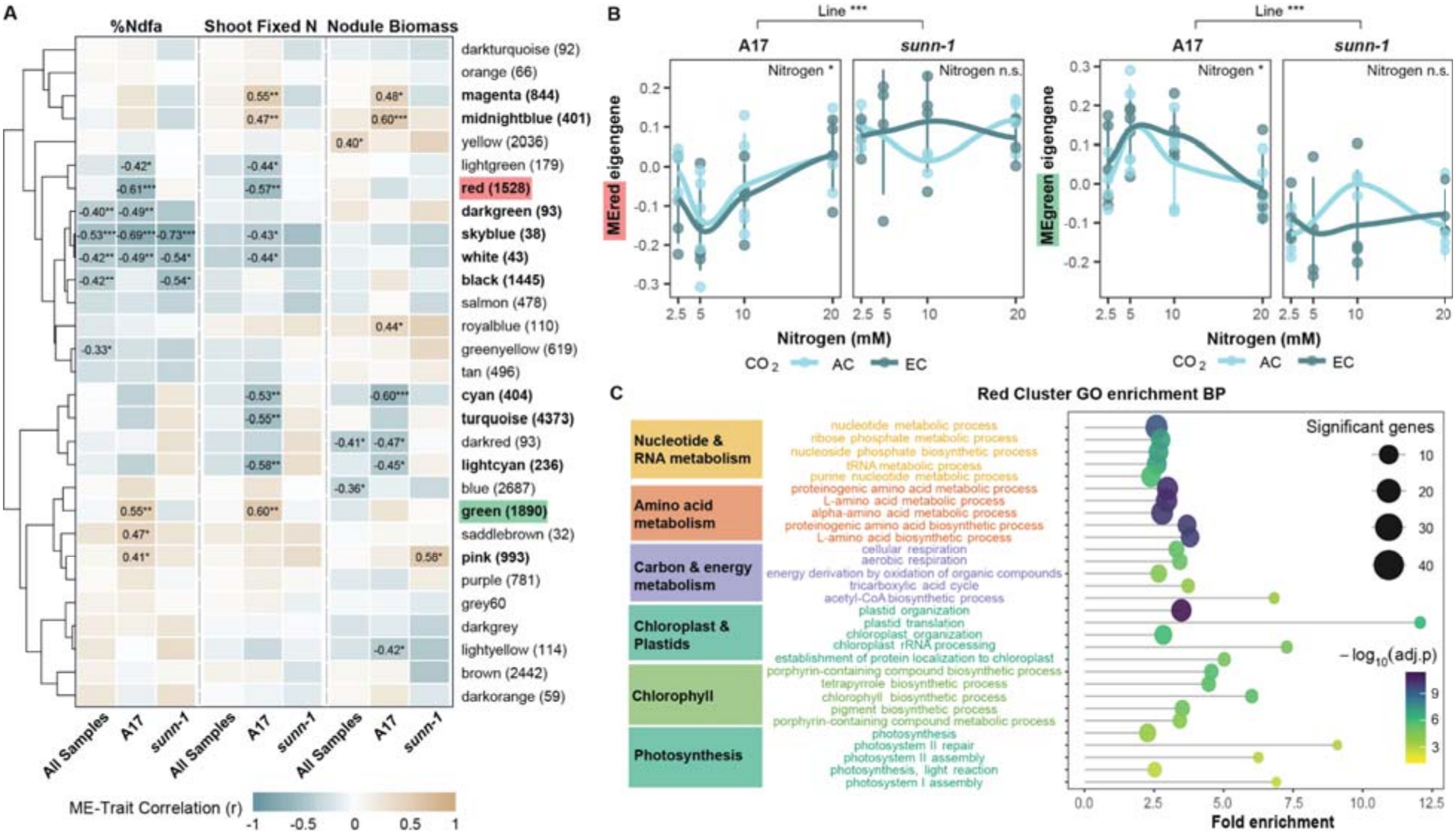
Co-expression networks with disrupted nitrogen responses in *sunn-1* are associated with BNF-related traits. (A) Correlations between module eigengenes (MEs) and BNF-associated traits, including nodule biomass, percent nitrogen derived from atmosphere, and total shoot fixed nitrogen. Asterisks indicate significant correlation (B) Module eigengene expression patterns of the red and green co-expression modules across nitrogen treatments. Asterisks indicate significant differences between A17 and *sunn-1* across all conditions or nitrogen effects within each line (* (p-value < 0.05), ** (p-value < 0.01), *** (p-value < 0.001)). (C) Significantly enriched GO terms represented by genes in the red module (adjusted p-value < 0.05). **Alt Text:** Graphical representation of correlation analysis for each module eigengene expression values and traits associated with biological nitrogen fixation such as, percent nitrogen derived from atmosphere, shoot fixed nitrogen and nodule biomass (subfigure a) with line plots showing module eigengenes expression (subfigure b) and the significantly enriched functional pathway of genes grouped into the red co-expression module (subfigure c).

Within these BNF-trait correlated co-expression modules, expression of genes involved in nitrogen and photosynthesis show altered expression in the *sunn-1* mutant (Figure S6B). Notably, we observed higher expression of *chlorophyll synthase* and *ycf54*, which encodes an essential auxiliary subunit in the chlorophyll biosynthesis pathway (Chen et al., 2021; Hunter and Morey-Burrows). Expression of several nitrate transporters, such as *MtNPF4*, *MtNPF5*, and *MtNPF6*, as well as *MtCEPD1* and *MtCEPD2* which are involved in positive systemic nitrogen signaling (Ohkubo et al., 2017; Gautrat et al., 2020), are downregulated in *sunn-1*, suggesting altered nitrate transport, distribution, and shoot-to-root signaling in the mutant (Figure S6B). Overall, these co-expression networks suggest that loss of SUNN disrupts both shoot sensing of root BNF activity and the downstream transcriptional regulation of nitrogen and photosynthesis related processes (Figure S6B).

## NAC family transcription factors emerge as regulators of BNF trait-associated gene regulatory networks

Because SUNN is a receptor-like kinase rather than a DNA-binding transcriptional regulator, its effect on disrupted nitrogen signaling in the leaf transcriptome must be mediated through yet unknown downstream transcriptional signaling pathways. We constructed a gene regulatory network (GRN) to identify transcription factors (TFs) that connect the BNF signal perceived by SUNN and the gene expression patterns observed in the trait-related co-expression modules. We inferred interactions between 1,087 Medicago TFs and targets in the 15 trait-related WGCNA co-expression modules (modules in bold in Figure 4 and Figure S5A) and the DEGs not present in these modules, resulting in a total of 14,616 genes. Four network inference methods were used to create a consensus GRN (see Materials and Methods) comprising 232 TFs, 12,182 genes, and 101,721 edges (Figure 5A, Supplemental Dataset 4). The inferred consensus GRN exhibited a scale-free-like topology, in which most TFs and target genes had relatively few connections, with a small subset functioning as highly connected network hubs (FigureS7A).

**Figure 5.**
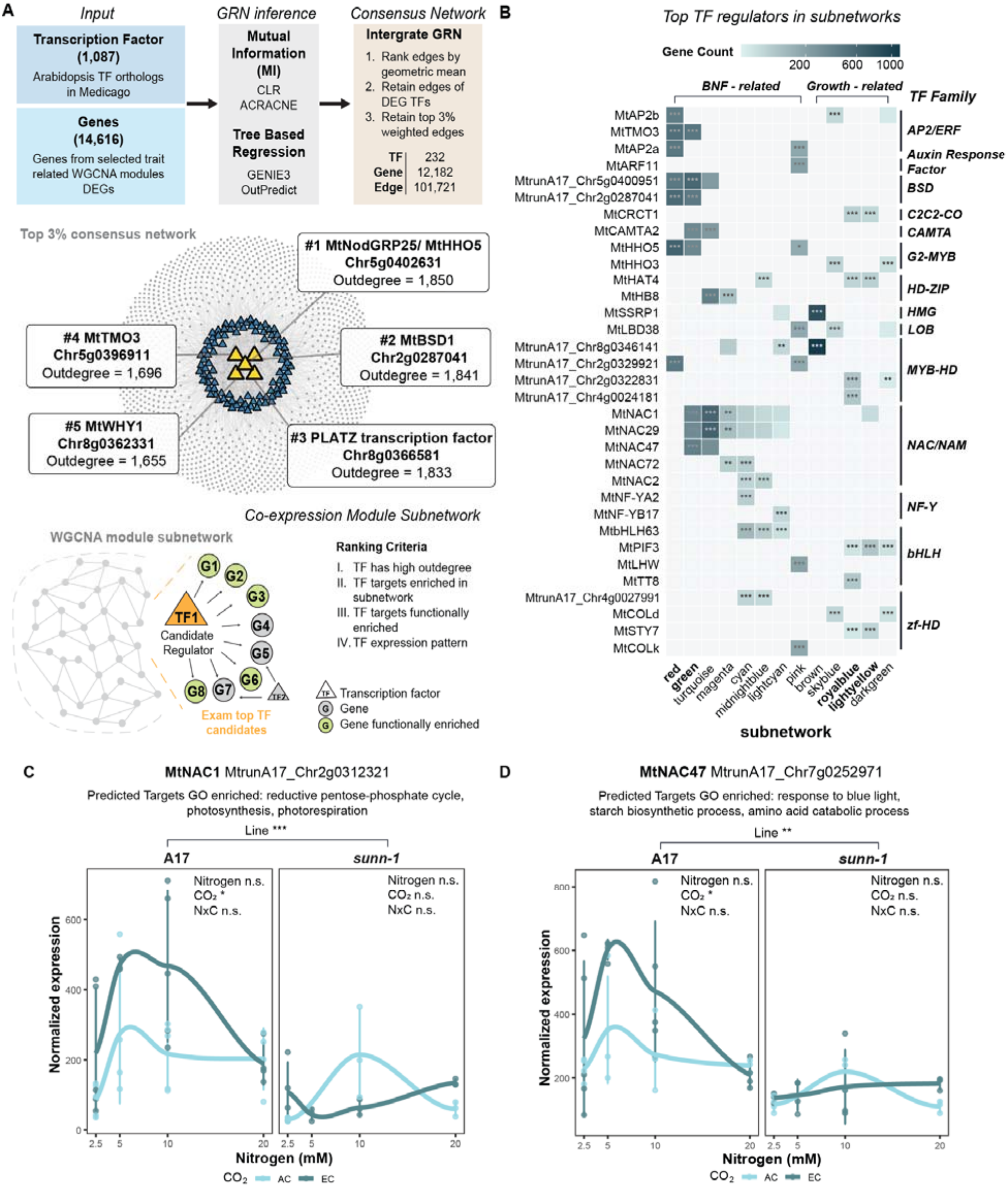
MtNAC1 and MtNAC47 are predicted TF candidates in regulating BNF-trait associated co-expression modules. (A) Workflow for constructing the consensus gene regulatory network and prioritizing transcription factor candidates. (B) Summary of selected top-ranked transcription factors across selected trait-associated subnetworks. Target gene counts are shown only when a transcription factor is ranked among the top 10 candidates within a given subnetwork. Asterisks indicate significant enrichment of the transcription factor’s targets within the subnetwork relative to its targets in the full consensus network, determined using a hypergeometric test. (* (adjust p-value < 0.05), ** (adjust p-value < 0.01), *** (adjust p-value < 0.001)). (C and D) normalized expression of candidate TF MtNAC1 and MtNAC47, respectively. Asterisks indicate significant differences between A17 and *sunn-1* across all conditions or nitrogen effects within each line (* (p-value < 0.05), ** (p-value < 0.01), *** (p-value < 0.001)). Go enrichment terms reflect functional enrichment of the TF’s predicted target genes in the consensus GRN. **Alt Text:** Graphical illustration of the pipeline for building gene regulatory networks (subfigure a) with a summary figure showing top-ranked transcription factors across trait-associated subnetworks (subfigure b), and line plot illustrating candidates TF MtNAC1 and MtNAC47 expression levels across all conditions (subfigure c and d, respectively).

To identify TF–target relationships relevant to the measured traits, we extracted subnetworks containing genes from the trait-associated co-expression modules and ranked candidate TF regulators within each subnetwork. A total of 15 subnetworks correlated to growth and BNF traits were identified, with varying numbers of TFs, target genes, and regulatory interactions (Figure S7B, Supplemental Dataset 5). Several TFs from the bHLH, MYB, C2C2-CO-like, and zinc finger families were identified as candidate regulators in growth-related subnetworks (Figure 5B). The expression of these TFs generally maintained their nitrogen and CO_2_ responses in the *sunn-1* mutant. Some TFs, such as *MtCRCT1*, showed consistently lower expression in *sunn-1*, whereas others, such as *MtHHO3*, showed little difference between the two lines (FigureS7E-F).

Across the BNF-related trait subnetworks, members of the NAC transcription factor families emerged as prominent candidate regulators (Figure 5B). MtNAC1 ranked among the top TF candidates in six BNF-related subnetworks, with 1,185 of its 1,502 predicted targets represented across these subnetworks (Table S2). The expression of *MtNAC1* was downregulated in *sunn-1*, and its expression in A17 showed a significant CO_2_ response (Figure 5C). The predicted target genes of MtNAC1 are strongly enriched for photosynthesis related processes (Figure 5C, Table S2). MtNAC47 is the top regulator in two BNF-related subnetworks (green and turquoise), which together contain 720 of the 1,053 MtNAC47 predicted target genes in the consensus network. Similar to *MtNAC1*, the expression of *MtNAC47* showed clear nitrogen and significant CO_2_ expression responses in A17, whereas these responses were largely absent in the *sunn-1* mutant (Figure 5D). Other NACs family regulators (*MtNAC29, MtNAC47* and *MtNAC2*) identified as top regulators across multiple BNF-related trait subnetworks also showed lower expression in *sunn-1*. Their predicted target genes were largely enriched in plant growth related processes, such as cell wall biosynthesis and organization (Table S2).

In addition to the NAC family TF regulators, MtHHO5 (MtrunA17_Chr5g0402631) and MtTMO3 (MtrunA17_Chr5g0396911), identified as the most influential TFs in the consensus GRN, were predicted to regulate genes across three BNF-related subnetworks (red, green, and pink, Figure 5C). These target genes were largely enriched for autophagy and cellular response to starvation, consistent with the functional profile of DEGs downregulated in the *sunn-1* mutant (Figure 3D, Table S2). Expression of *MtHHO5* and *MtTMO3* significantly responded to nitrogen in A17, but in the *sunn-1* mutant responses to nitrogen were absent and expression was higher compared to A17 (Figure S7C-D).

## MtNAC47 is a transcriptional activator of genes involved in defense and amino acid catabolism

We evaluated selected GRN-predicted regulators using DNA affinity purification sequencing (DAP-seq) and TF overexpression assays through transient expression. DAP-seq of MtNAC1 and MtNAC47 identified 54,671 and 20,738 binding peaks, respectively, that were shared by two independent replicates for that TF. Most MtNAC1 and MtNAC47 peaks (50.7% and 46.3%) were in distal intergenic regions, and 15.9% and 21.6% were in promoters (Figure S8A). The top 1000 peaks for both TFs share a GTAACT resembling that of *Arabidopsis* NAM and other NAC-family TFs (Figure 6A, Table S3). Promoter-localized peaks identified 8,163 and 4,326 bound genes for MtNAC1 and MtNAC47, respectively (Figure S8B). The bound targets of MtNAC47 are significantly enriched for transmembrane transport and amino acid catabolism (Table S4).

**Figure 6.**
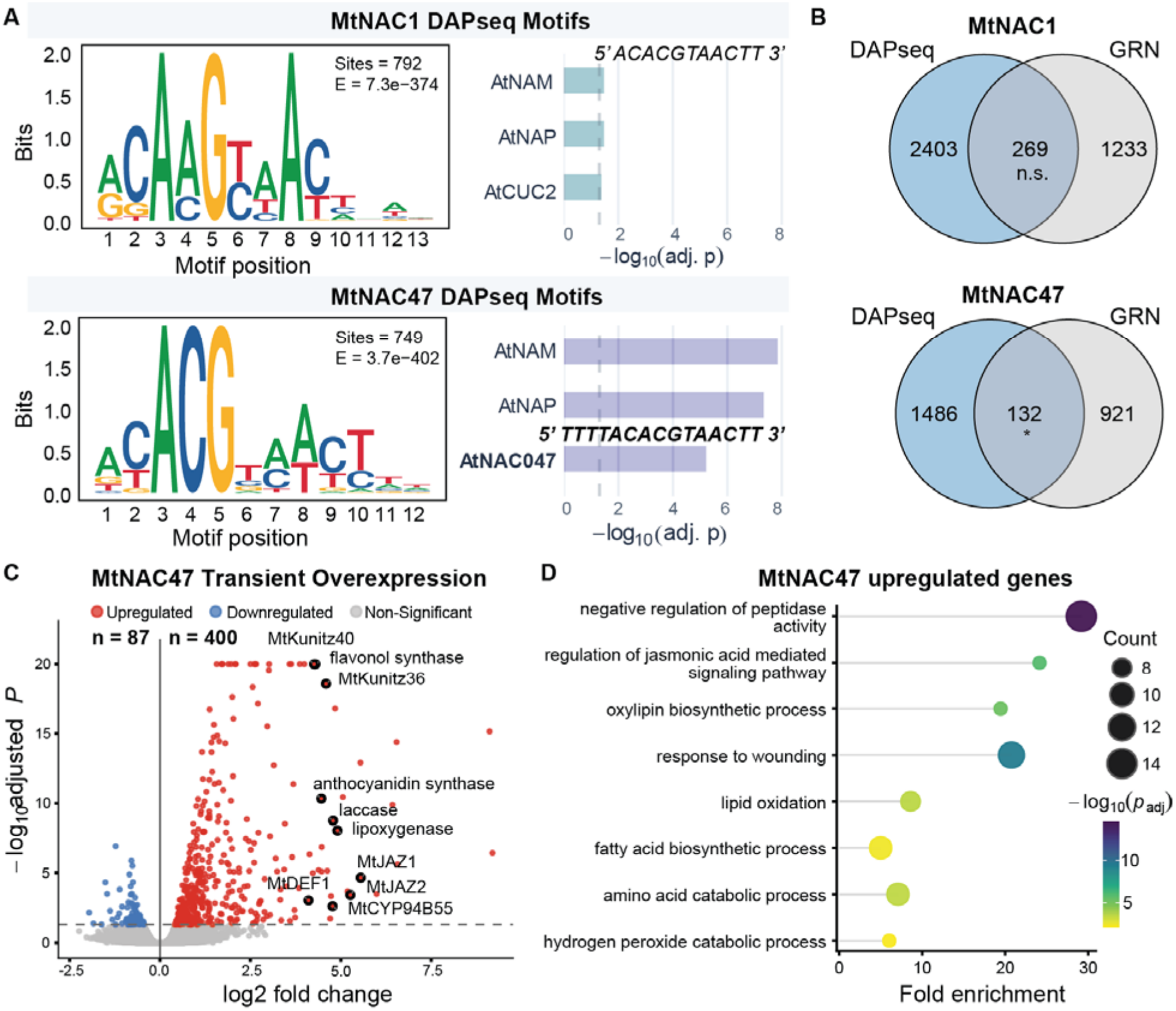
Validation of predicted MtNAC47 target genes using DAP-seq and transient over-expression. (A) Binding motifs of MtNAC1 and MtNAC47 from top 1000 DAP-seq peaks and top three significantly matched motifs from *Arabidopsis thaliana* for each motif query. (B) Overlap of DAP-seq targets with leaf GRN predicted targets, using all 14,992 genes included in GRN inference as a common background. Asterisks indicate significant overlap (* (p-value < 0.05), ** (p-value < 0.01), *** (p-value < 0.001)). (C) DEGs of MtNAC47 overexpression versus empty vector control (adjusted p-value < 0.05). (D) Biological process enrichment of genes upregulated by MtNAC47 (adjusted p-value < 0.05). **Alt Text:** Graphical illustration of identified promoter binding motifs of MtNAC1 and MtNAC47 with significant similarity to Arabidopsis ortholog (subfigure a), and representation of overlap of DAP-seq target with the leaf GRN prediction (subfigure b). A volcano plot representing differentially expressed genes of MtNAC47 overexpression (subfigure c) and the functional pathway enrichment of upregulated genes due to MtNAC47 transient overexpression (subfigure d).

We next compared DAP-seq bound targets of the two TFs with the predicted targets from the consensus GRN. 269 and 132 bound genes were also predicted as target genes by MtNAC1 and MtNAC47, respectively (Figure 6B). The overlap was significantly enriched for MtNAC47 (Fisher’s exact test, p-value = 0.0349) but not for MtNAC1 (Fisher’s exact test, p-value =0.475). Interestingly, 93 out of 132 bound targets of MtNAC47 (70.5%) have a positive co-expression pattern (Fisher’s exact test, p-value = 1.60×10^-6^), suggesting MtNAC47 may act as a transcription activator.

To test the gene regulation effect of MtNAC47 in vivo, we transiently overexpressed MtNAC47 in the shoot of A17. Compared against the empty-vector control, the overexpression of MtNAC47 resulted in 487 DEGs, with 87 down-regulated DEGs and 400 up-regulated DEGs (Figure 6C, Table S5), further confirming its role as a transcription activator. The up-regulated DEGs were enriched for regulation of peptidase activity and defense related processes, such as the jasmonic acid signaling pathway and hydrogen peroxide catabolism (Figure 6D, Table S6). The DEGs are also enriched for the amino acid catabolic process, agreeing with the biological process enriched from the DAPseq targets of MtNAC47 (Figure 6D, Table S6).

## Discussion

This study investigated how SUNN influences plant growth and transcriptional responses to nitrogen levels in shoots under ambient and elevated CO environments. Our results show that loss of SUNN function alters nodulation and nitrogen-dependent growth and disrupts perception of nitrogen status in the leaf. Through GRN analysis, we identify several TF candidates of importance in regulating shoot nitrogen and carbon balance. Collectively, we propose that SUNN is an essential component for regulating carbon-nitrogen signaling in *Medicago truncatula* shoots in addition to its role in the autoregulation of nodulation (AON) process (Figure 7).

**Figure 7.**
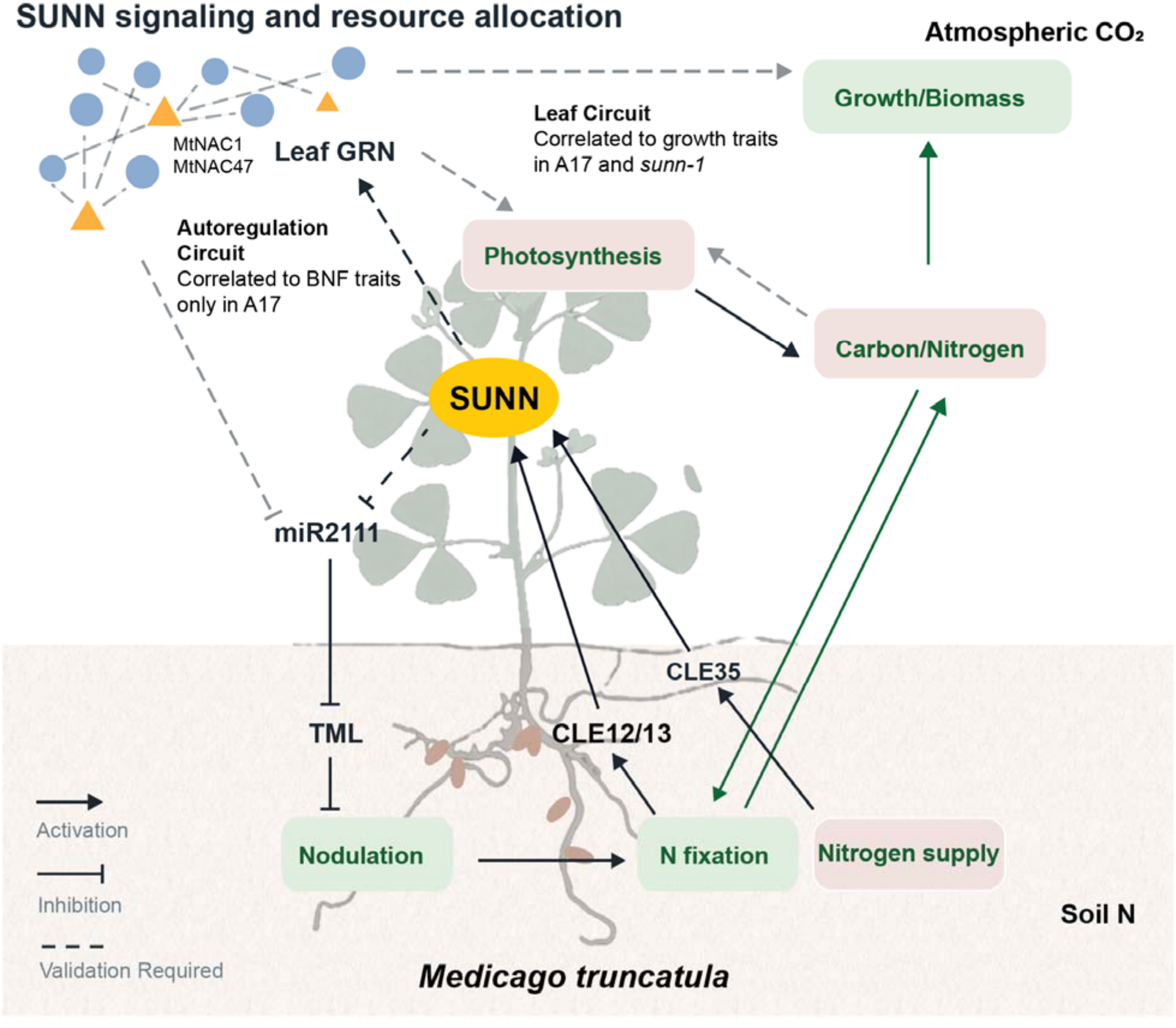
Proposed model of SUNN pathways in regulating plant metabolism. **Alt Text:** Graphical representation of SUNN-mediated signaling pathway and downstream GRN with dual roles in autoregulation of nodulation and shoot carbon-nitrogen balance.

## Loss of SUNN alters nitrogen-dependent shoot growth in addition to nodulation

The role of SUNN in systemic AON is well established, but whether it also has a more general signaling role in shoots is less well understood. The most prominent shoot phenotypic difference between A17 and *sunn-1* is their growth response to nitrogen supply, where the total biomass of *sunn-1* is comparable to A17 under low nitrogen conditions but lower than A17 at higher nitrogen levels (Figure 1B). This pattern is consistent with Goh et al. (2018), who reported that the reduction in shoot and root biomass in *sunn* and other AON mutants was pronounced at higher nitrate concentrations. The prevailing explanation of the reduced biomass in supernodulating lines is that these plants are over-investing carbon in nodules, especially when nitrogen is abundant in the soil (Schnabel et al., 2005; Goh et al., 2018; van Noorden et al., 2025).

This model raises the question of how supernodulating lines will respond when carbon is more abundant, such as in plants grown at elevated CO_2_. Cabeza et al. (2014) and Qiao et al. (2021) found that elevated CO_2_ increased biomass in *sunn* mutants, but plants were still significantly smaller than A17. In this study, when both nitrogen and CO_2_ were manipulated, we also observed that elevated CO_2_ increased the biomass in both *sunn-1* and wild type A17, yet *sunn-1* remained smaller than A17 at high nitrogen levels (Figure 1B). Indeed, this growth deficiency occurs despite the fact that *sunn-1* mutants have the same amount of total and fixed shoot nitrogen as A17 across nearly all treatments (Figure 2 A & C).

A possible explanation for the growth defect in *sunn* plants is that the excess nodules in this line are a sink that divert carbon from growth. However, the supernodulating *rdn1-1* (ROOT DETERMINED NODULATION) mutant, which acts upstream of SUNN in the AON pathway, had greater shoot biomass than A17 at several CO_2_ levels (Qiao et al. 2021). The authors of that study concluded that growth was not reduced due to the supernodulation phenotype itself, but that defective SUNN likely disrupted plant growth through other mechanisms. Our physiological and gene expression data support the idea that *sunn* mutants are misallocating carbon and nitrogen resources, as *sunn-1* plants produced excess chlorophyll (Figure 2D) and unproductively invested in translational (Figure 3C) and photosynthetic (Figure 4C) machinery. Together, these results strongly suggest that SUNN is not only important for AON but also for correct perception of the nutrient status in the shoot with important consequences on plant growth.

### SUNN alters the baseline expression of many nitrogen-responsive genes in leaves

In *Medicago truncatula*, *SUNN* encodes a CLAVATA1-like leucine-rich repeat receptor kinase that responds to root-to-shoot mobile CLE peptides (Penmetsa et al., 2003; Schnabel et al., 2005; Jin et al., 2012). Previous transcriptomic studies involving *sunn* mutants have primarily characterized root responses to systemic nitrogen signals (Lagunas et al., 2019; Schnabel et al., 2023; Pereira et al., 2024). However, the impact of SUNN on transcriptional responses in shoot tissues remains poorly characterized. Building on the physiological differences between A17 and *sunn-1*, we thus examined leaf transcriptomes in each line across the different nitrogen and CO conditions and identified a broad set of genes with altered expression in *sunn-1*. A large proportion of the genes differentially expressed in the *sunn-1* mutant also responded to nitrogen treatments, but very few genes had a line by nitrogen interaction effect (Figure 3A-B). We suggest that the SUNN-signaling pathway primarily shifts the baseline expression of nitrogen-responsive genes in leaves rather than substantially changing how these genes respond to nitrogen.

Co-expression network analysis also supports this interpretation as most genes from the nitrogen and genotype intersection were enriched in modules (brown, red and green) whose eigengene expression significantly varied in *sunn-1* (Figure S6A, Figure 4B). Module-to-trait correlation across both lines revealed the brown module significantly correlated with shoot C/N ratio. In contrast, only when module-trait correlation was examined within each line, did we observe that the red and green modules showed significant correlations with %Ndfa and shoot fixed nitrogen in A17 but not in *sunn-1* (Figure 4A & Figure S5A). Schnabel et al. (2023) was the first group to examine the leaf transcriptome of *sunn-4* seedlings. They narrowly focused on genotype-dependent responses to rhizobial inoculation and identified four genes. Two of these, the MYB transcription factor (Medtr3g111880; MtrunA17_Chr3g0141601) and a hypothetical protein gene (Medtr4g121913; MtrunA17_Chr4g0068251), also showed altered expression in our *sunn-1* leaf transcriptome and belonged to the BNF-correlated modules which are disrupted in *sunn-1* (Figure S6B). Taken together, these results suggest that loss of SUNN disrupts internal C/N balance and the sensing of BNF signals at the leaf transcriptome level.

## Disrupted transcriptional signaling in *sunn-1* may contribute to altered nitrogen responses in shoots

Although SUNN plays an important role in systemic nodulation regulation, the mechanism linking its signaling to downstream gene expression changes in shoot is unclear. Therefore, we constructed a GRN to identify candidate transcription factors that may mediate these changes. Based on the consensus networks of genes from trait-related WGCNA modules, we identified candidate regulators, including MtHHO5, MtBSD1, MtTMO3, and MtWHY1 (Figure 5A, Figure S7). Among these candidates, *MtHHO5* and *MtTMO3* are of particular interest as these TFs are expressed at higher levels in *sunn-1* and lack the nitrogen response observed in wild type (Figure 5B, Figure S7C-D). In addition, their arabidopsis orthologs have been characterized in nitrogen signaling and nitrogen-dependent shoot growth (Abualia et al., 2022; Hinckley et al., 2026). Specifically, *AtHHO5* was induced under high nitrogen conditions and directly repressed nitrate-responsive genes.The Arabidopsis *hho5* mutant exhibited reduced biomass and lower total nitrogen content compared to the wild type across all nitrogen levels (Hinckley et al., 2026). The expression of AtCRF2, ortholog of MtTMO3, is induced by the nitrate level in shoots and is found to participate in cytokinin-mediated regulation of shoot growth and systemic nitrogen signaling (Poitout et al., 2018; Abualia et al., 2022). The nitrogen-responsive expression of these two TFs in wild-type Medicago is consistent with what is observed in *Arabidopsis*, suggesting they have a conserved role in regulating nitrogen responses.

Within the BNF-associated trait subnetworks, the NAC family transcription factors emerged as the top regulators. Specifically, MtNAC1 and MtNAC47 showed strong downregulation in *sunn-1*, with target genes involved in biological processes including photosynthesis, amino acid metabolism and starch metabolism (Figure 5D, Figure S8C). Previous research documented that the MtNAC1 ortholog in *Arabidopsis*, AtNAC1, regulates lateral root development, with overexpression leading to increased plant growth (Xie et al., 2000). GmNAC11, the MtNAC47 ortholog in soybean, promotes nodulation (Hao et al., 2011). Although previous work demonstrated that NAC TFs impact root and nodule development, our results indicate they may also regulate shoot nitrogen metabolism. Thus, we evaluated the GRN prediction using DAP-seq. In short, DAP-seq identified distinct DNA-binding motifs for MtNAC1 and MtNAC47 and demonstrated binding of 269 and 132 GRN-predicted targets, respectively (Figure 6A-B). MtNAC47 recognized the same CGT DNA-binding core as the soybean ortholog, GmNAC11 (Hao et al., 2011). Transient TF overexpression further demonstrated that MtNAC47 likely acts as a transcriptional activator, with many up-regulated genes enriched for defense related processes, regulation of protein metabolic process and amino acid catabolism (Figure 5C-D, Table S5).

In addition to TF regulation, MtNAC47 regulated genes were significantly enriched in pathways related to translation and post-translational processes (Figure 3B&C), indicating that SUNN-mediated signaling may also occur at the proteomic level. One possibility is a link between SUNN signaling and the Target of Rapamycin (TOR) kinase, which integrates nutrient and energy signals to regulate growth (Xiong et al., 2013; Tulin et al., 2021). In our data, TOR expression was lower in *sunn-1* than in A17, though it did not meet the genome-wide significance threshold (DESeq2 adjusted p-value = 0.066) (Figure S9). As our analysis was limited to transcriptomic data, future work will address possible connections between TOR and SUNN signaling pathways.

### Proposed model and future direction

Our experiments indicate that mutation of SUNN disrupts nitrogen-dependent growth responses, leading to enriched shoot nitrogen that does not translate to effective growth. Through analysis of the shoot transcriptome, we propose a model where the SUNN receptor-like kinase is essential in integrating the shoot nitrogen signaling related to BNF activity to modulate the expression of nitrogen-responsive TFs. These nitrogen-responsive TFs subsequently regulate genes involved in photosynthesis, amino acid metabolism, and protein modification (Figure 7). These results also raise new questions, such as whether specific TFs are affected directly by the SUNN-signaling pathway, or if the change is the result of downstream signaling or physiological changes, such as altered C/N ratio in the shoot. For example, further examination is needed to address whether these candidate TFs could mediate regulation of miR2111 or other shoot-derived signals, and if mutation of those TF also leads to an altered growth phenotype in Medicago. Overall, this study extends our understanding of SUNN-mediated autoregulation by identifying TF candidates that may link SUNN’s regulatory effect to changes in shoot gene expression, providing foundational knowledge of how shoots integrate their nitrogen status with nodulation signals through SUNN in *Medicago truncatula*.

## Acknowledgements

We thank Drew Kim and Dylan Wombacher for their assistance with experimental work. We also thank Professor Katy Heath for providing the rhizobial strains used in these experiments and Professor Jean-Michel Ané for providing A17 and *sunn-1* seeds. We gratefully acknowledge Dr. Sean Ooi and Professor Wendy Yang for performing the elemental analyses, as well as the DNA Services Core Facility at the Roy J. Carver Biotechnology Center for sample processing and sequencing.

## Author Contributions

YW and MDB designed the research. YW, KdS and EL performed the factorial experiments. YW performed the TF overexpression assays and analyzed the RNA-seq data. AS and LBL performed DAP-seq and analyzed the resulting data. YW, AS, KdS, LBL and MDB wrote and edited the manuscript.

## Supplementary Material

### Supplementary Figures

Figure S1 *sunn-1* has lower plant biomass but greater nodule biomass compared to A17

Figure S2 Nitrogen assimilation and light harvesting are similar between A17 and *sunn-1*. Figure S3 Relatively few genes showed a significant two-way interaction effect

Figure S4 Selection of WGCNA soft threshold and co-expression network correlation

Figure S5 Co-expression cluster correlation with growth related trait are not disrupted in *sunn-1* mutants

Figure S6 Expression of individual genes in photosynthesis and nitrogen were altered in the *sunn-1* mutant

Figure S7 Construction of consensus gene regulatory networks (GRN) and subnetworks, and normalized expression of selected TFs

Figure S8 Genomic distribution of MtNAC1 and MtNAC47 DAP-seq peaks and overlap between the two transcription factors.

Figure S9 Expression of *MtTOR*.

### Supplementary Tables

Table S1 Gene Ontology (GO) enrichment of WGCNA co-expression modules

Table S2 Gene Ontology (GO) enrichment of candidate TF target genes in the consensus network and top-regulated subnetworks.

Table S3. TOMTOM motif similarity results for MtNAC1 and MtNAC47 motifs characterized from top 1,000 DAP-seq peaks.

Table S4. Gene Ontology (GO) enrichment of bound TF target genes identified from DAPseq Table S5. Differentially expressed genes in MtNAC47-overexpressing samples relative to empty-vector controls.

Table S6. Gene Ontology (GO) enrichment of upregulated DEGs from MtNAC47 overexpression (top 50 terms by significance is shown)

### Supplementary Datasets

Supplementary Dataset 1 Measurement of physiological traits

Supplementary File 2 Differentially Expressed Genes with all coefficients combined Supplementary File 3 WGCNA module assignments

Supplementary File 4 Consensus GRN Supplementary File 5 Trait Subnetworks

### Funding information

This work is supported by an award to MDB from the Agriculture and Food Research Initiative, Physiology of Agricultural Plants program, project award no. 2024-67013-42312, from the U.S. Department of Agriculture’s National Institute of Food and Agriculture.

### Data Availability

Measurements of physiological traits and summarized count files are provided as attached supplementary files.

The bioinformatics analysis pipeline and code for generating the figures are available at https://github.com/YuchenWang28/M.truncatula_sunn1_analysis

The raw sequencing data from the shoot RNA-seq, DAP-seq, and TF overexpression assays have been deposited in the National Center for Biotechnology Information Gene Expression Omnibus (GEO) database, with accession numbers GSE355349, GSE355334, and GSE355331.

