## Supplemental Figures for "SUNN-mediated signaling modulates shoot carbon-nitrogen balance and symbiotic nitrogen fixation in *Medicago truncatula*"

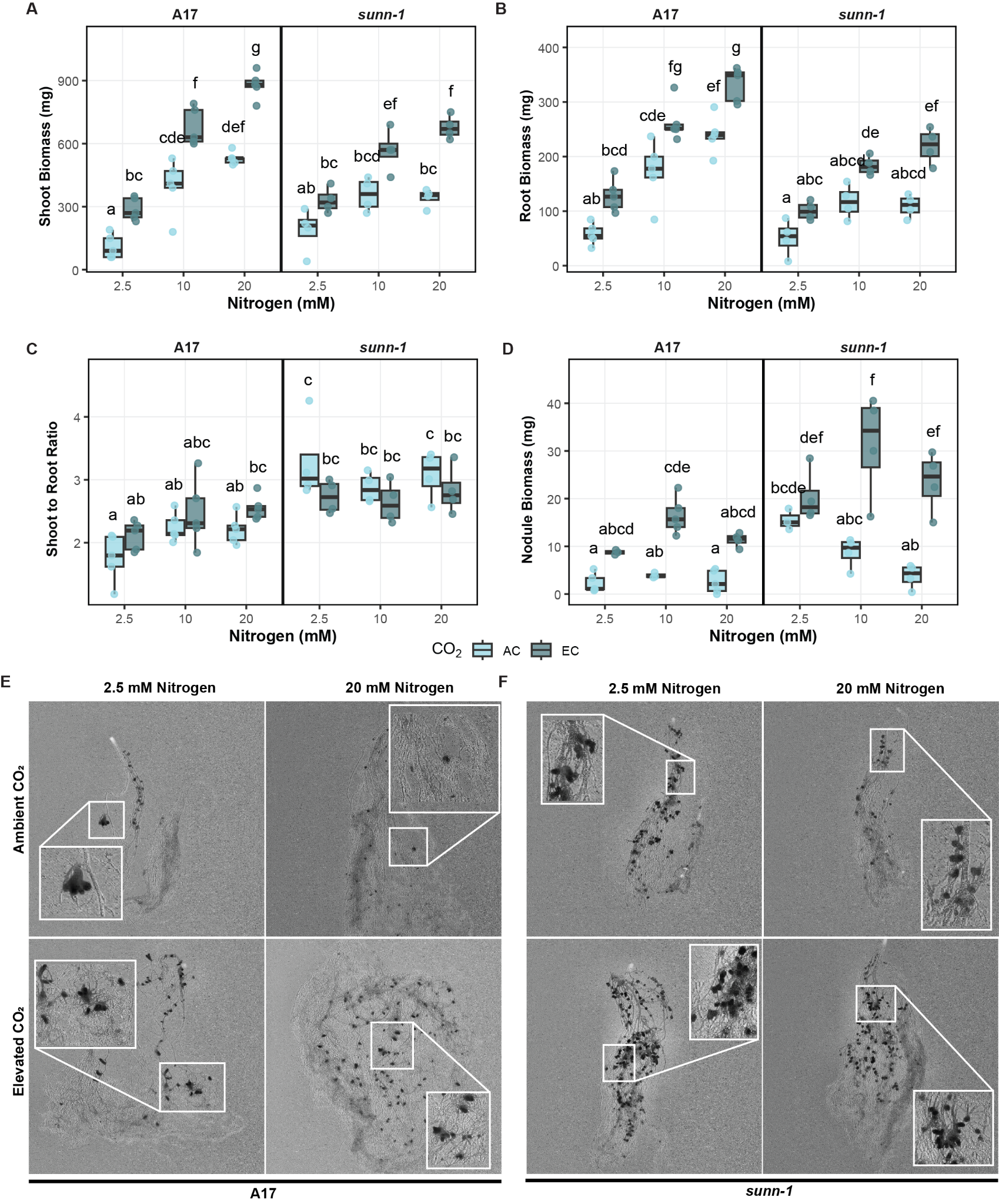

### Figure S1 *sunn-1* has lower plant biomass but greater nodule biomass compared to A17

(A-B) Dried shoot biomass and dried root biomass (C) Shoot to root biomass ratio (D) Dried nodule biomass (E-F) Nodule morphology captured by hyperspectral camera to identify fixing nodules in A17 and *sunn-1*. Dark areas indicate active fixing nodules, light grey to white is root tissue background. Lowercase letters indicate Tukey-adjusted groupings of a three-way ANOVA (line × nitrogen × CO₂). Groups that do not share a letter differ significantly (P < 0.05).

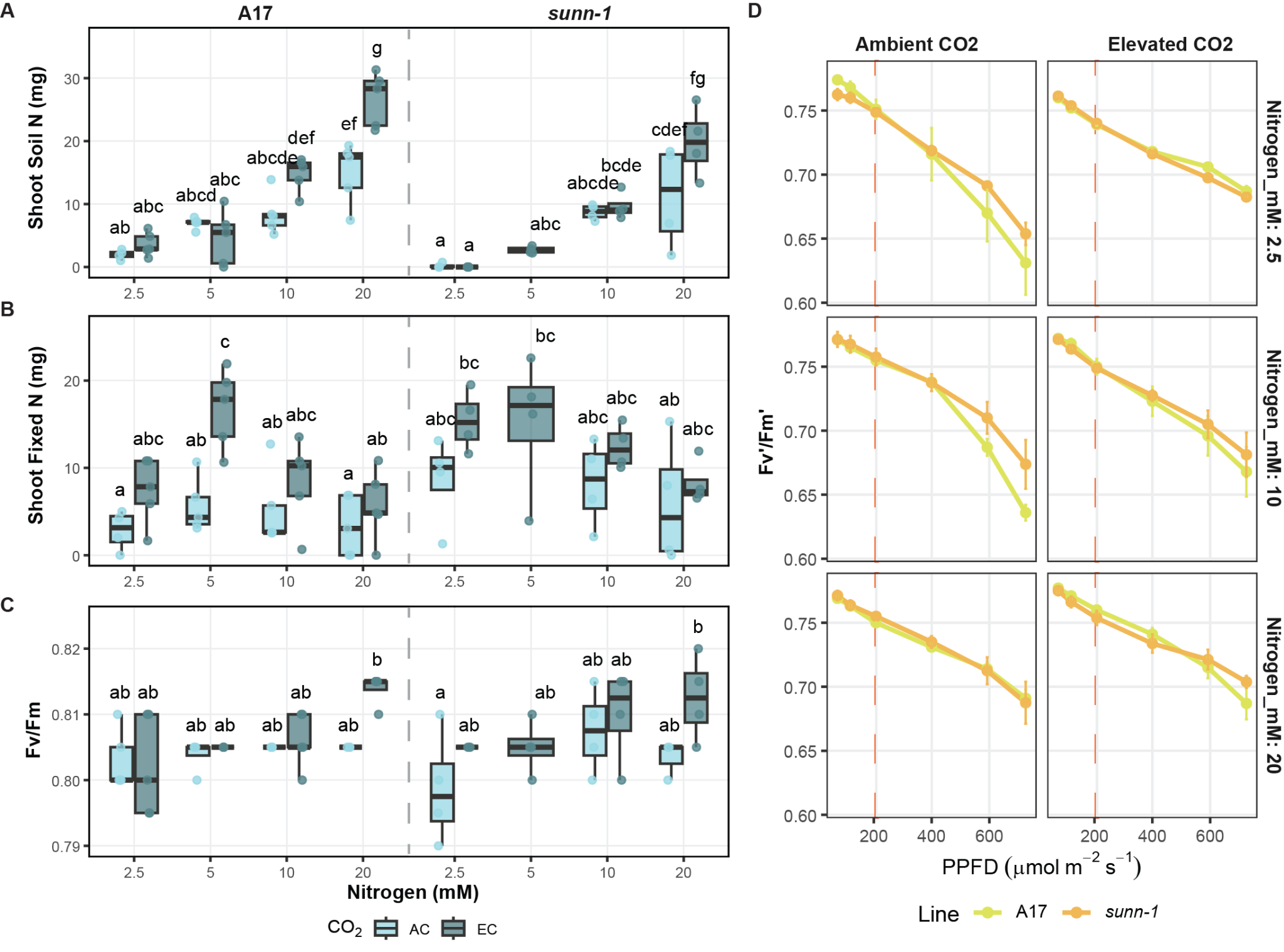

### Figure S2 Nitrogen assimilation and light harvesting are similar between A17 and *sunn-1*.

(A) Shoot soil nitrogen. (B) Shoot Fixed N. (C) Maximum Photosystem II efficiency (QY max). (D) Fv’/Fm’ light response curves with a yellow dashed line indicating light level the plant are growing under. Lowercase letters indicate Tukey-adjusted groupings of a three-way ANOVA (line × nitrogen × CO₂). Groups that do not share a letter differ significantly (P < 0.05).

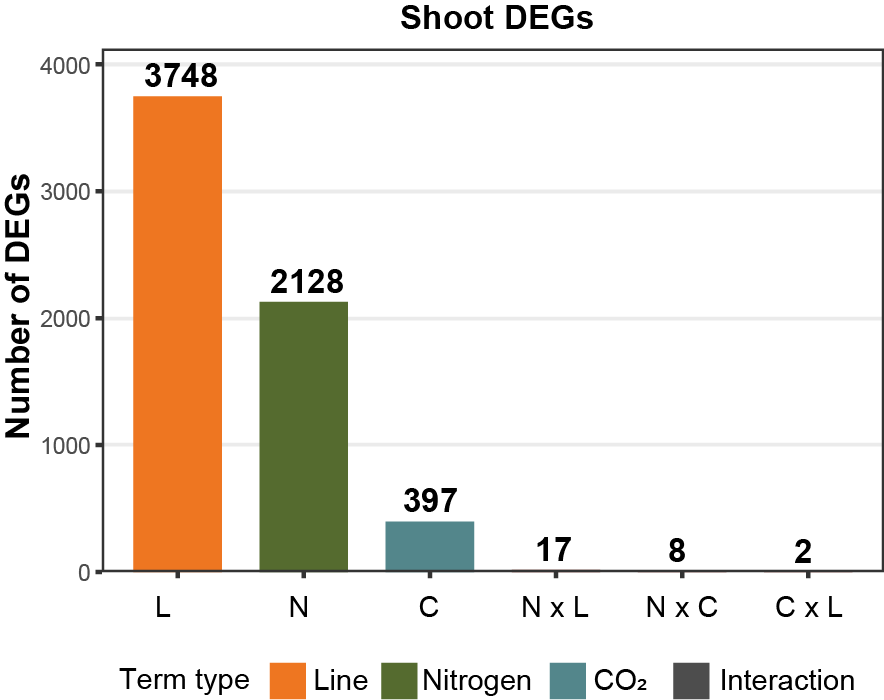

### Figure S3 Relatively few genes showed a significant two-way interaction effect

Number of differentially expressed genes associated with each main effect and interaction term.

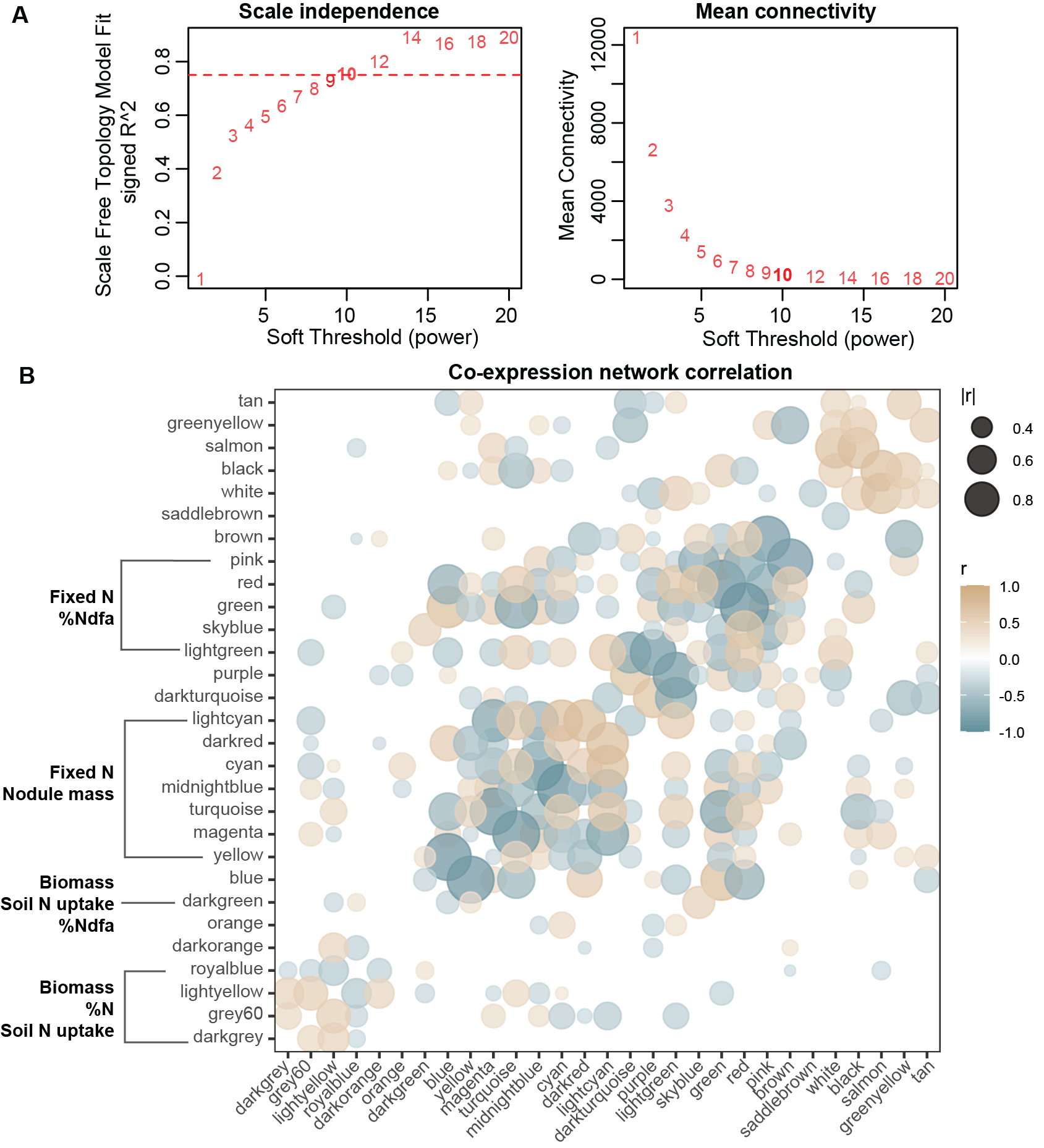

### Figure S4 Selection of WGCNA soft threshold and co-expression network correlation

(A) Scale-free topology model fit and mean connectivity across candidate soft threshold powers. (B) Module–module correlations for the identified co-expression modules (p.adj <0.05), with selected modules showing associations with physiological traits summarized.

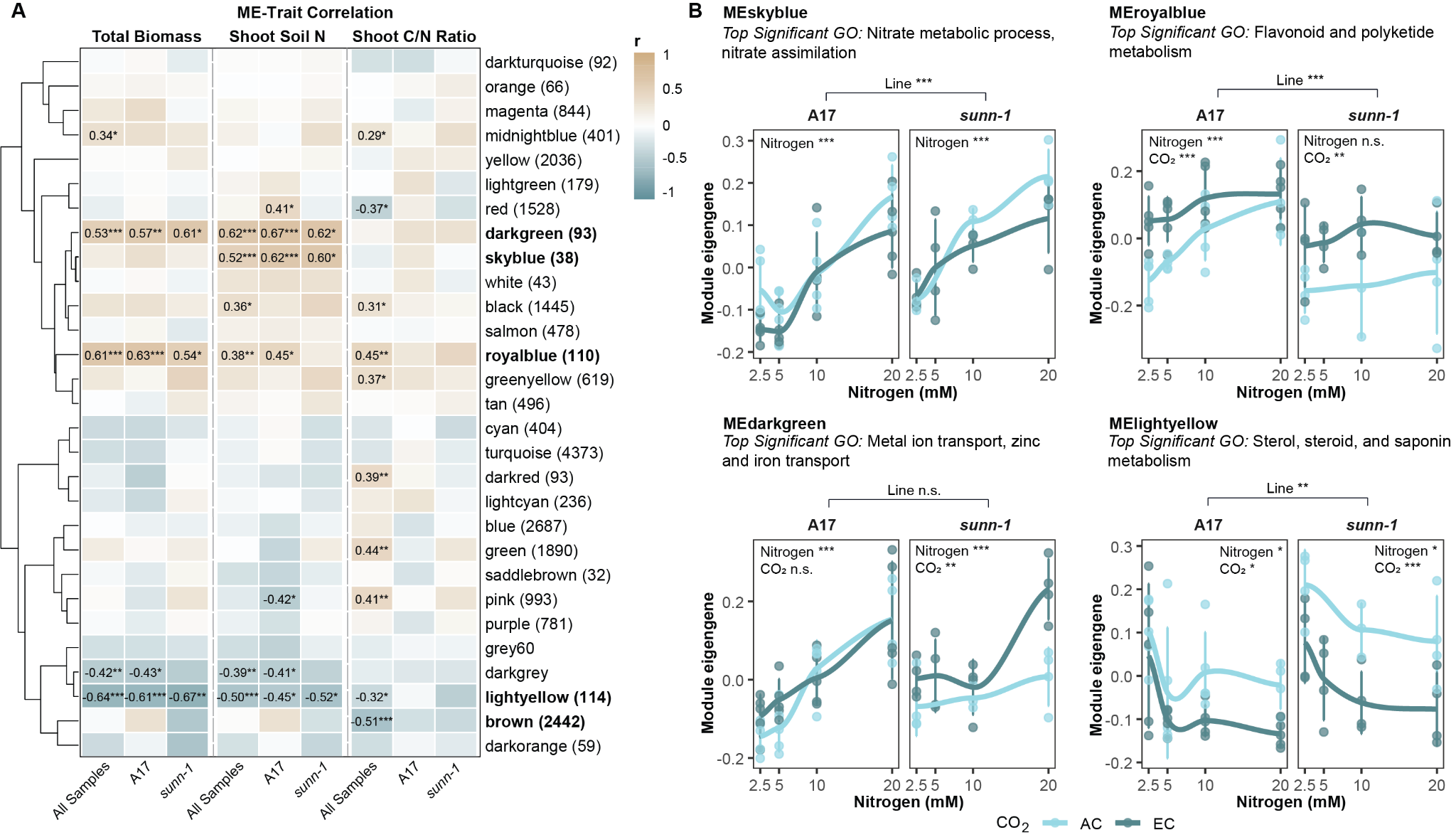

### Figure S5 Co-expression cluster correlation with growth related trait are not disrupted in *sunn-1* mutants

(A) Correlations between module eigengenes (MEs) and physiological traits, including total biomass, shoot soil nitrogen, and C/N ratio across all samples. (B) Module eigengene expression patterns and the most significantly enriched GO terms among genes within each co-expression module (adjusted p-value < 0.05). Asterisks indicate significant differences between A17 and *sunn-1* across all conditions or nitrogen effects within each line (* (p-value < 0.05), ** (p-value < 0.01), *** (p-value < 0.001)).

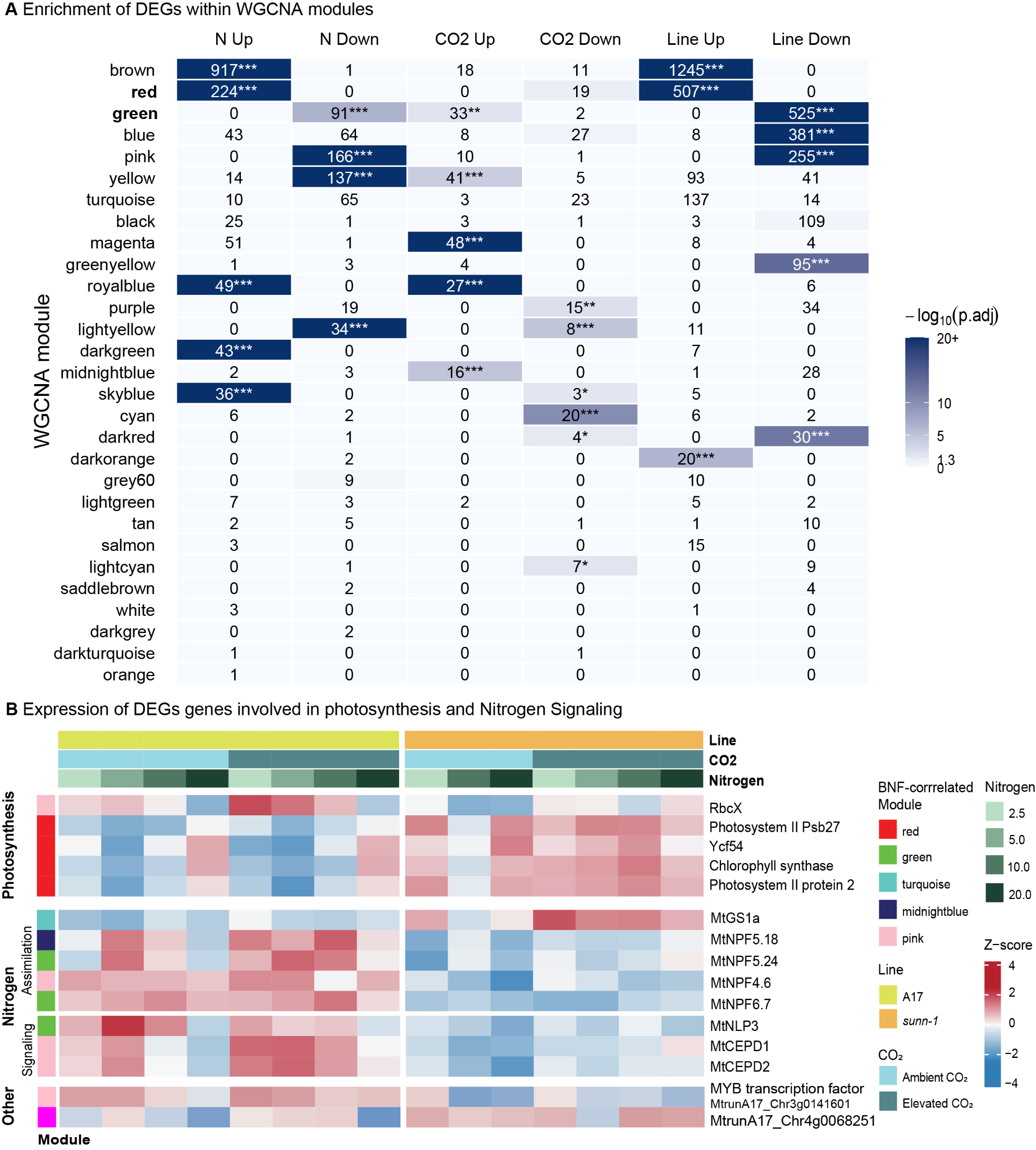

### Figure S6 DEGs respond to both nitrogen and line are in BNF-related trait WGCNA modules.

(A) Enrichment of up and downregulated DEGs within WGCNA modules. Labels in cells indicate DEG counts, and blue intensity represents enrichment significance. Enrichment was assessed using one-sided Fisher’s exact tests against all genes that went into WGCNA analysis. Asterisks indicate significant enrichment (* (p-value < 0.05), ** (p-value < 0.01), *** (p-value < 0.001)). (B) Expression of selected line-responsive shoot genes from BNF-correlated co-expression modules. Colors show row z-scores of mean normalized expression across genotype, CO₂, and nitrogen treatments.

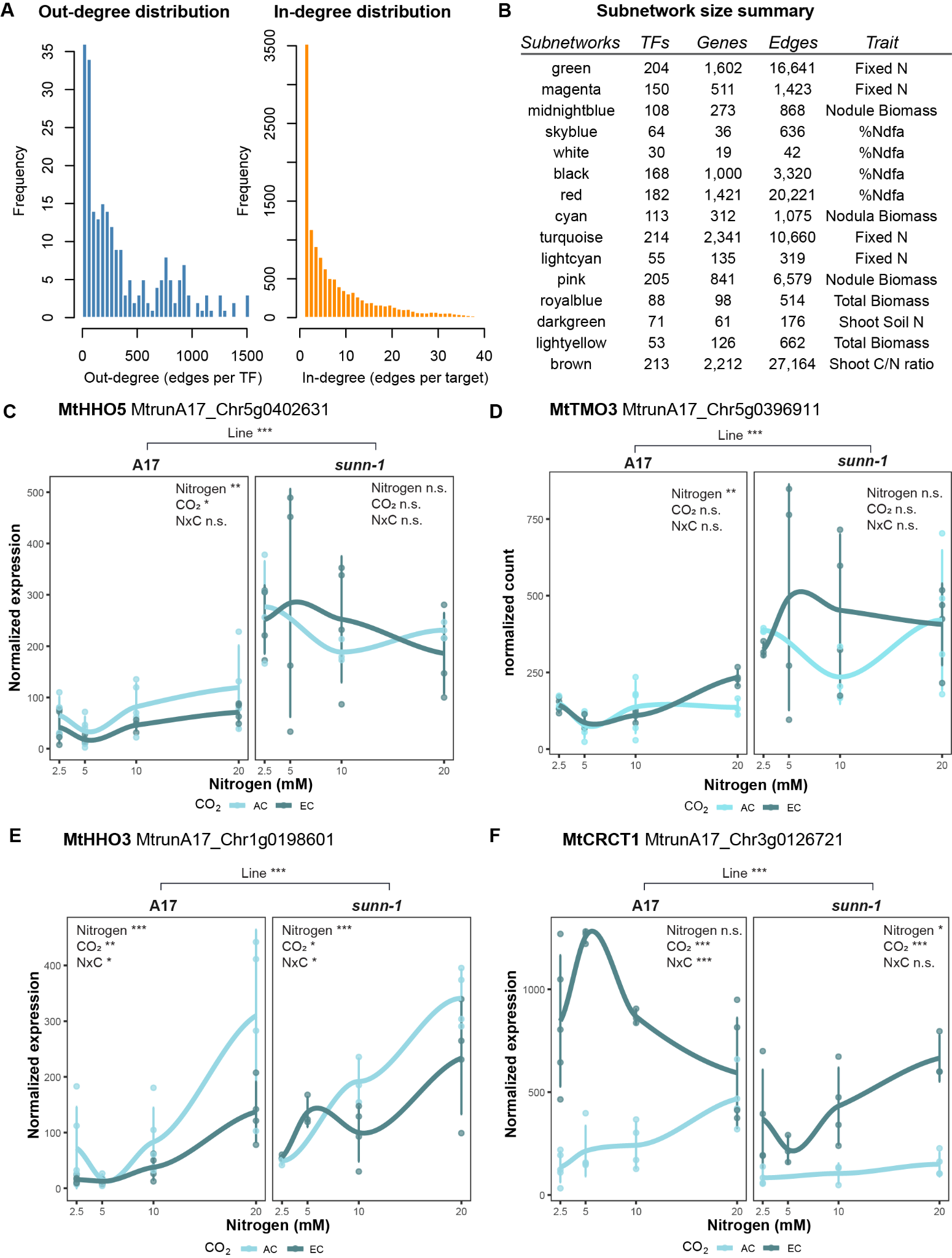

### Figure S7 Construction of consensus gene regulatory networks (GRN) and subnetworks and normalized expression of selected TF candidates

(A) Outdegree and Indegree of TF and target genes from the top 3% consensus network. (B) Trait subnetwork summary. (C-F) Expression of MtHHO5, MtTMO3, MtCRCT1 and MtHHO3, respectively. Asterisks indicate significant differences between A17 and *sunn-1* across all conditions or nitrogen effects within each line (* (p-value < 0.05), ** (p-value < 0.01), *** (p-value < 0.001)).

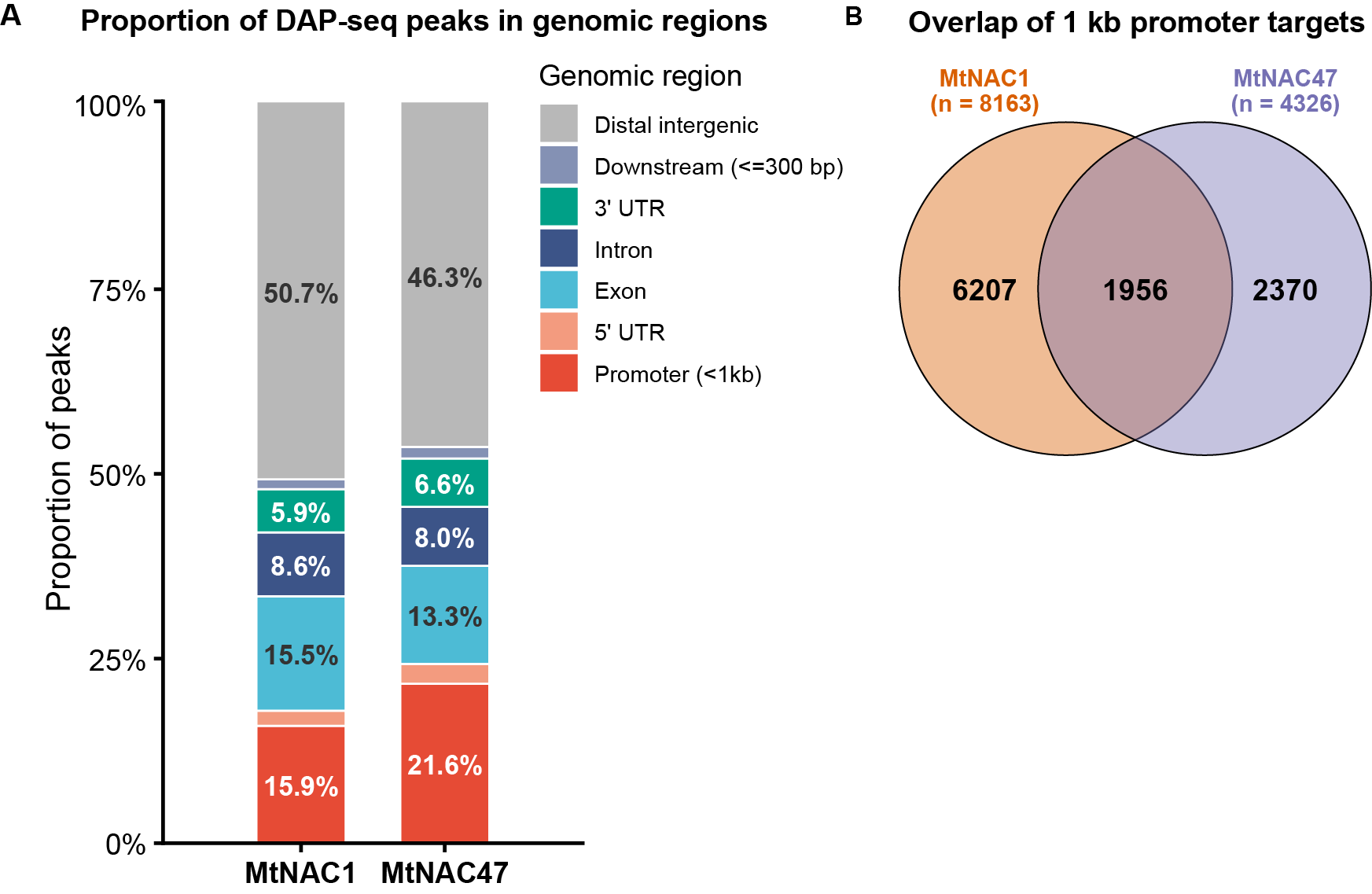

### Figure S8 Genomic distribution of MtNAC1 and MtNAC47 DAP-seq peaks and overlap between the two transcription factors.

(A) Proportion of MtNAC1 and MtNAC47 DAP-seq peaks assigned to each genomic region. (B) Overlap of genes with a MtNAC1 or MtNAC47 DAP-seq peak within 1 kb of the transcription start site.

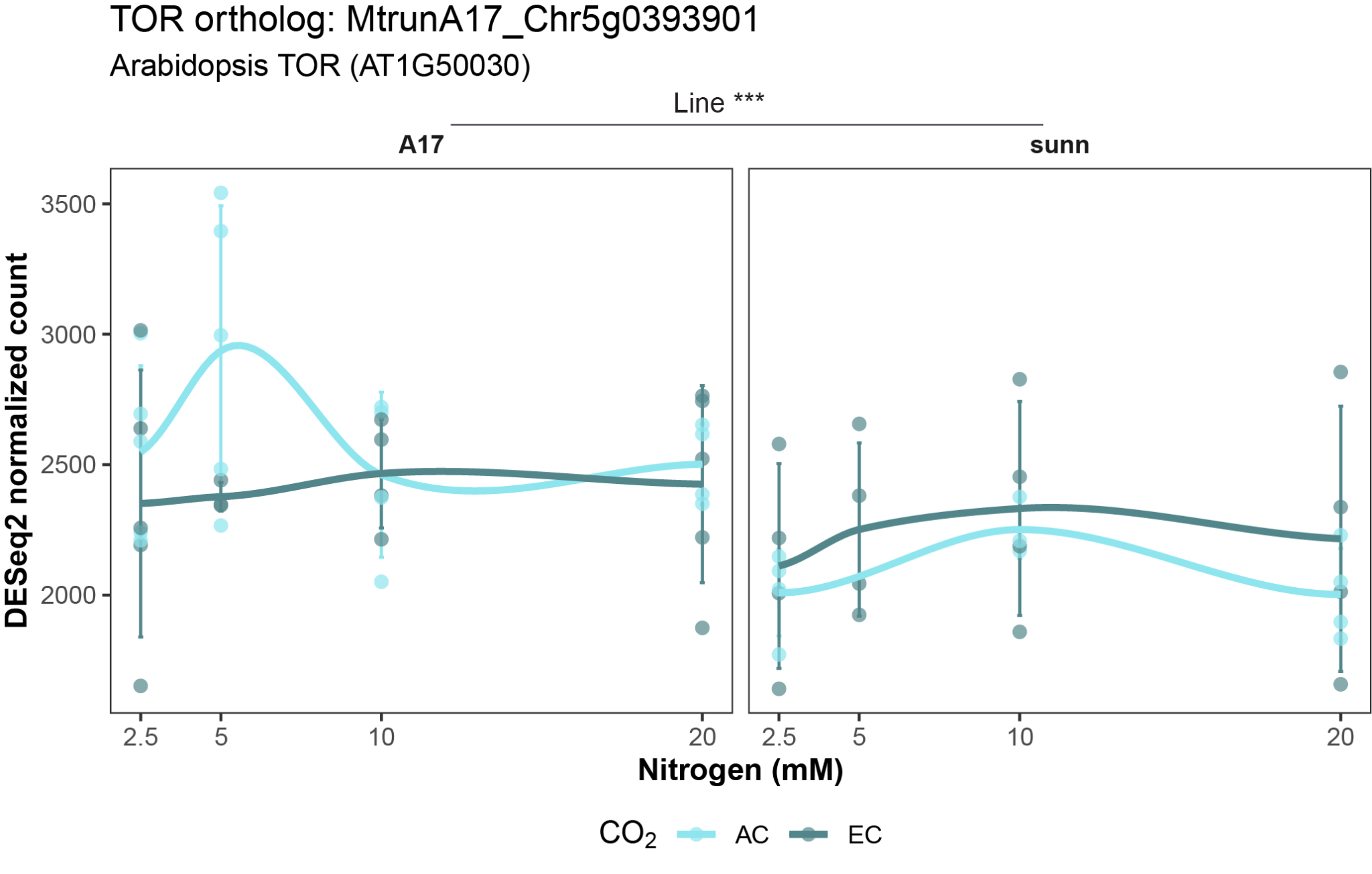

### Figure S9 Expression of *MtTOR*

Asterisks indicate significant differences between A17 and *sunn-1* across all conditions or nitrogen effects within each line (* (p-value < 0.05), ** (p-value < 0.01), *** (p-value < 0.001)).
